# AnnoTuneAgent: reliable local-first cell-type annotation with selective cloud escalation

**DOI:** 10.64898/2026.12.29.777346

**Authors:** Zhao Li, Aaron W. James, Shengxuan Li

## Abstract

**Motivation:** Large language model (LLM) tools such as GPTCelltype annotate single-cell clusters accurately from marker genes, but return natural-language labels requiring post hoc Cell Ontology (CL) mapping. Moving from raw counts to reviewed annotations also requires separate preprocessing code and manual assessment of uncertain calls.

**Results:** AnnoTuneAgent (ATA, v0.2.8) addresses these steps in a three-call Python workflow (read_10x/read_geo → prepare → run) built for users with limited coding experience. A locally fine-tuned Qwen3.5-4B cell-type annotation model (Q6_K via llama.cpp) constrained by GBNF grammar decoding over ≤12 candidates selects a dictionary label, which the pipeline reports directly with its associated CL identifier. A validation-selected action-margin threshold (0.75) and deterministic marker-based checks decide whether to name, abstain, or escalate, logging the evidence and reason for every cluster. Even offline, flagged clusters include generated prompts for manual LLM-assisted review alongside editable Scanpy code for relabeling and reordering. Across 16 held-out human and mouse scRNA-seq/snRNA-seq datasets (249 clusters; 235 judged), offline 4B (0% API) assigned labels to 66.3% of all clusters (68.9% judged coverage) at 90.1% ontology-compatible precision among named clusters (62.1% overall CL-DAG accuracy [CL-Right]; 44.3% Exact), cutting incorrect assignments nearly in half versus marker scoring with the same deterministic marker-based checks (16 vs 29 at comparable coverage, adj. p = 0.014). Selective escalation to gpt-5.2 was applied to 84/249 clusters (33.7%) and yielded 75.7% CL-Right (178/235), with fewer incorrect assignments than marker scoring plus gpt-5.2 (29 vs 39, adj. p = 0.047). GPTCelltype served as a reference comparator, with its free-text labels mapped to CL post hoc.

**Availability and implementation:** Apache-2.0 Python package at https://github.com/leelieber2025/AnnoTuneAgent (tag v0.2.8); Q6_K weights (Qwen3.5-4B-annotune.Q6_K.gguf) at https://huggingface.co/lieberlee/annotune-qwen3.5-4b-gguf; archived AnnoTuneAgent v0.2.8 software source code at https://doi.org/10.5281/zenodo.24092828; per-cluster predictions in Supplementary Table S2.

## 1. Introduction

Cluster-level cell-type annotation still limits reproducibility across single-cell RNA-seq (scRNA-seq) and single-nucleus RNA-seq (snRNA-seq) studies. Reference classifiers—SingleR [1], CellTypist [2], Seurat/Azimuth [3,4], scANVI [5], and scArches [6]—perform well when a same-species, same-tissue atlas exists, but degrade under cross-species gene conversion or omit uncovered tissues. Marker-scoring methods—ScType [7], SCSA [8], scCATCH [9], Garnett [10], CellAssign [11], SCINA [12], and scSorter [13]—run offline without reference atlases, yet fixed linear scores struggle with closely related subtypes, tumor microenvironments (TMEs), and snRNA-seq dropout. Foundation models such as scGPT [14], Geneformer [15], GenePT [16], and Cell2Sentence [17] learn general gene representations but still require downstream reference mapping or task-specific tuning for standardized labeling.

Large language models (LLMs) annotate clusters directly from differential expression tables. Following GPTCelltype [18], tools such as AnnDictionary [19], LICT [20], CellTypeAgent [21], CASSIA [22], mLLMCelltype [23], CellReasoner [24], and NanoCellAnnotator [25] added multi-agent reasoning, consensus voting, marker checks, or local open-weight backends (e.g., NanoCellAnnotator [25] for spatial label sets; CASSIA [22] for local OpenAI-compatible servers), while CellWhisperer [26] links transcriptomes and text for multimodal chat exploration. Even so, routine deployment still requires separate preprocessing scripts, post hoc mapping of free-text or composite labels (e.g., ‘T cells / NK cells’) to Cell Ontology (CL) [27] identifiers, explicit abstention gating to flag uncertain clusters, and offline reproducibility independent of cloud application programming interface (API) drift.

AnnoTuneAgent (ATA, v0.2.8) integrates raw-data preprocessing, clustering, traceable ontology-linked annotation, and reporting into three Python calls (read_10x or read_geo → prepare → run; Fig. 1). Per cluster, it ranks ≤12 candidates from curated marker panels, runs a locally fine-tuned Qwen3.5-4B (Q6_K) annotation model under llama.cpp’s GGML Backus–Naur Form (GBNF) grammar to choose one candidate or abstain (‘escalate’), gates calls with a risk–coverage-tuned action-logit margin (0.75), and applies deterministic marker-based checks. Two-thirds of clusters (66.3%, 165/249; 68.9% of judged, 162/235) finish offline under pinned GGUF weights with direct CL identifiers; abstained clusters (33.7%, 84/249; 31.1% of judged) can stay blank, back off to a parent lineage, subcluster, or escalate selectively. Every cluster decision is logged with marker evidence and editable Scanpy relabeling code.

**Figure 1.**
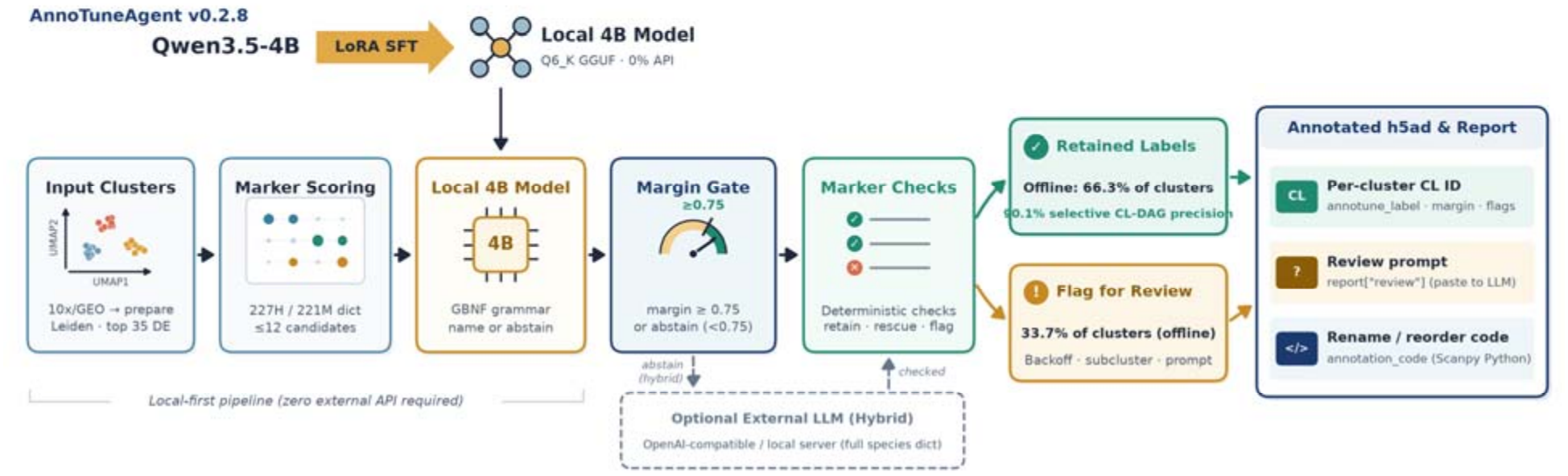
AnnoTuneAgent v0.2.8 workflow. Visual overview of the local-first selective annotation pipeline. Top: low-rank adaptation (LoRA) supervised fine-tuning turns Qwen3.5-4B into a pinned Q6_K GGUF local annotation model (via llama.cpp, 0% API). Main flow (left to right): raw 10x/GEO counts ingested via read_10x or read_geo and preprocessed with prepare yield Leiden clusters and top-35 Wilcoxon differentially expressed genes (Input Clusters); curated species marker dictionaries (227 human [55 tissue-agnostic core + 172 across 30 organ panels] / 221 mouse [51 core + 170 across 30 organ panels]) rank ≤12 candidates per cluster under the high_neg evidence schema (Marker Scoring); the local 4B model decodes under a per-cluster GBNF grammar to select one candidate or abstain (Local 4B Model); action-logit margin gating (Margin Gate; threshold ≥0.75) and deterministic marker-based checks (Marker Checks) govern label retention and review. In offline mode, deterministic marker-based checks run directly (rescuing uniquely supported subtypes where applicable), retaining labels on 66.3% of all 249 benchmark clusters (68.9% of 235 judged) at 90.1% selective CL-DAG precision (Retained Labels, green) while routing remaining flagged clusters to parent backoff, subclustering, or generated prompts for manual LLM-assisted review (Flag for Review, amber; 33.7% of 249, 31.1% of judged). When an optional OpenAI-compatible escalation endpoint is configured (dashed path; commercial cloud or institution-hosted local server over the full 233 human / 229 mouse selectable dictionary), clusters abstained by the local 4B model after margin gating are escalated before deterministic marker-based checks are applied. All paths converge into the annotated h5ad and structured JSON report containing per-cluster Cell Ontology (CL) IDs (annotune_label), margins and marker-check flags, prioritized generated prompts for manual LLM-assisted review (report[“review”]), and editable Scanpy Python code (annotation_code) for renaming, dropping, and reordering cell-type labels.

## 2. Methods

### 2.1 Marker dictionary, candidate ranking, and prompt schema

AnnoTuneAgent ships curated human (227 dictionary cell types: 55 tissue-agnostic core entries active when tissue=None and 172 entries across 30 organ-specific pages; 233 selectable names including parent-only lineages during escalation) and mouse (221 dictionary cell types: 51 core entries when tissue=None and 170 entries across 30 organ pages; 229 selectable names) marker tables (markers.tsv). Each entry stores positive markers, optional supporting markers, lineage-excluding negative markers, a dictionary parent, and a Cell Ontology identifier (CL ID) linked to the packaged CL directed acyclic graph (DAG; release v2026-06-08) [27]. Of the 238 packaged CL mappings, 166 are reviewed exact matches and 72 are proposed close matches flagged for future audit; every dictionary name maps to a CL ID. Passing --tissue activates the corresponding organ-specific panel alongside core immune and stromal lineages, focusing candidate ranking on biologically relevant tissue cell types while suppressing cross-organ false positives.

For routine end-to-end analysis, AnnoTuneAgent provides a concise three-call Python workflow— ata.read_10x (per-sample 10x .h5 or mtx matrices) or ata.geo_info / ata.read_geo (downloading Gene Expression Omnibus [GEO] series samples with study metadata into adata.obs), followed by ata.prepare (raw integer counts → quality control (QC), optional per-sample Scrublet [28] or SOLO [29] doublet removal with chip-calibrated multiplet rates via doublet_chip, optional ambient RNA denoising, library-size normalization/log1p, optional batch_key integration, and Leiden clustering) and ata.run (annotation and reporting)—reducing the scripting effort required for routine end-to-end analysis (Fig. 1). For cross-method comparability, benchmark datasets were preprocessed uniformly with Scanpy [30]: total-count normalization to 10,000 counts per cell, log1p transformation, 2,000 highly variable genes, 30 principal components, 15 nearest neighbors, and Leiden clustering [31] at resolution 0.6. Differential expression was assessed using one-versus-rest Wilcoxon rank-sum tests, and per-gene log2 fold changes (logFC) and detection fractions (pct_in, pct_out) were calculated. Specificity-weighted marker support ranks candidates, and at most 12 candidates enter the local prompt alongside the top 35 differentially expressed genes. Under the default high-positive/negative schema (high_neg), each candidate lists expressed positive markers, unmeasured panel genes absent from the expression matrix, strongly enriched negative markers (pct_in ≥ 0.25 and logFC ≥ 1.0), and mildly enriched negative markers (pct_in ≥ 0.10, pct_in − pct_out ≥ 0.05, and logFC ≥ 0.3), while dropping low-expression and absent positive markers. The system prompt retains the training-time field descriptions for consistency with fine-tuning (verbatim system prompt and JavaScript Object Notation (JSON) payload schema in Supplementary Note S1).

### 2.2 Training corpus, LoRA fine-tuning, and action-margin abstention

The training and development corpus comprised 362 public human and mouse scRNA-seq and snRNA-seq dataset IDs: 197 CELLxGENE UUIDs [32] (125 training, all 37 validation, and all 35 frozen-test), 68 GEO/ArrayExpress TME-atlas accessions (54 training and all 14 TME-development), and 97 training-only local public-atlas entries (56 base, 31 backfill, and 10 synthetic cross-lineage mixture entries derived from 67 unique public .h5ad studies; prefixes defined in Supplementary Table S3). No dataset ID crossed splits. After Leiden clustering, mapped author CL labels formed naming targets; cross-lineage mixtures, low-purity conflicts, 700 synthetic target-absent refusal rows (removing the gold label and its ancestor/descendant family from the candidates while keeping top DE genes), and 641 upsampled hard-conflict clusters formed abstention (‘escalate’) targets. Splits totaled 11,200 training rows (276 datasets: 7,783 human, 3,417 mouse; 7,282 name, 3,918 abstain), 868 validation rows (37 datasets: 734 human, 134 mouse), 999 frozen-test rows (35 datasets: 811 human, 188 mouse), and 316 TME-development rows (14 datasets; 162 judged clusters for prompt screening; Supplementary Table S3).

Qwen3.5-4B [33] was fine-tuned with bf16 LoRA supervised fine-tuning (SFT) [34] (r = 32, alpha = 32, dropout 0.0 on all seven linear projections; AdamW, learning rate (lr) = 1 × 10, cosine schedule, 5% warmup, max length 3,072 tokens, 2 epochs, assistant-token-only loss). The final SFT checkpoint was selected on the 868-row validation split over balanced direct preference optimization (DPO) [35], which gave no validation gain (paired bootstrap 95% confidence interval [CI] [−0.0005, +0.0096]) and more false abstentions. Via llama.cpp [36] (Q6_K GGUF, 3.4 GB, ∼4.5 GB peak video random-access memory [VRAM] on an NVIDIA RTX 2080 SUPER), a per-cluster GBNF grammar constrains output to ≤12 candidates or ‘escalate’. The action logit margin (log P(name) − log P(escalate)) is an operational risk-ranking score rather than a calibrated posterior (raw sigmoid expected calibration error [ECE] = 0.163 on frozen test; area under the receiver operating characteristic curve [AUROC] = 0.672 among named proposals, with quartile exact accuracy rising monotonically: 61.5%, 70.6%, 74.2%, 91.8%). Default threshold 0.75 was selected on validation data to raise mixed-cluster abstention while keeping overall exact accuracy near its plateau; on the 999-row frozen test split (Fig. 2d), it yields 73.1% coverage (730/999), 23.6% selective exact error (76.4% selective exact precision; 21.4% selective ontology error), 73.3% combined overall exact accuracy (732/999, combining 55.9% exact-named and correctly abstained rows), 69.3% abstention recall, and 60.6% mixed-cluster abstention recall.

**Figure 2.**
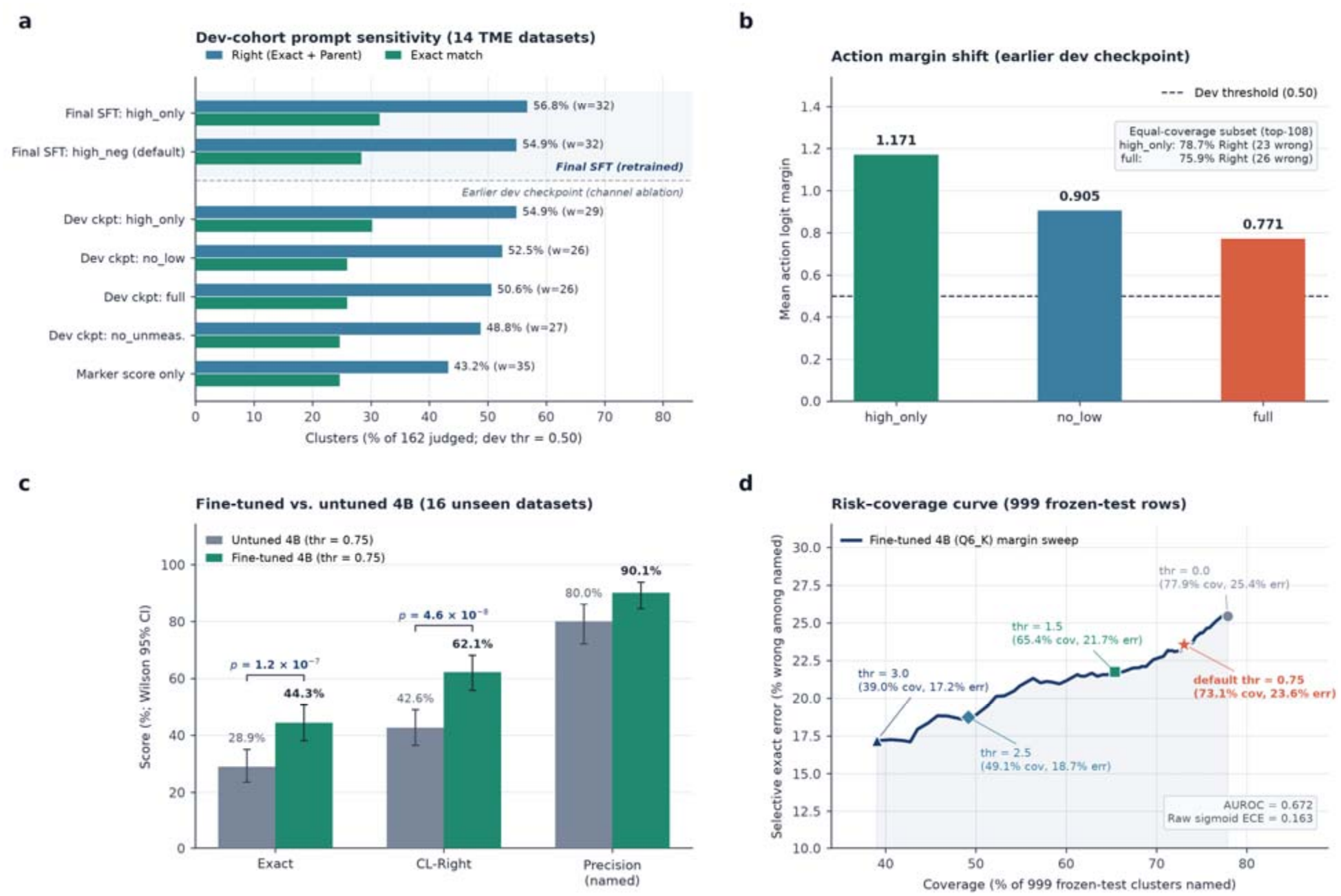
Prompt sensitivity, fine-tuning attribution, and risk–coverage gating. **a**, Paired prompt sensitivity on the 14-dataset TME development cohort (162 judged clusters, development threshold 0.50; dictionary Exact + Parent scoring), separated into the final retrained SFT checkpoint (top: high_only vs high_neg (default); final high_neg vs marker scoring alone: 54.9% vs 43.2%, McNemar *p* = 0.0054) and inference-time channel ablation on an earlier development checkpoint (bottom). **b**, Mean action logit margins on the earlier development checkpoint across high_only (1.171), no_low (0.905), and full (0.771); inset shows equal-coverage (top-108) comparison. **c**, Released fine-tuned 4B annotation model vs untuned Qwen3.5-4B under identical high_neg prompts and default threshold 0.75 on all 16 dataset-ID-disjoint benchmarks (235 judged clusters, full CL DAG scoring; error bars show Wilson 95% CIs [43]; paired McNemar tests [44]). **d**, Risk–coverage curve on the 999-row frozen test split (35 unseen datasets; AUROC = 0.672, raw sigmoid ECE = 0.163) sweeping the action-margin threshold from 0.0 to 3.0 (default 0.75 highlighted: 73.1% coverage, 23.6% selective exact error, 73.3% combined overall exact accuracy including correct abstentions). adj. *p*, Benjamini–Hochberg-adjusted exact McNemar *p* across the four primary comparisons [45]; *p*, unadjusted exact McNemar *p* (single or exploratory comparisons).

### 2.3 Deterministic marker-based checks and selective escalation

Each proposed label from the annotation model undergoes deterministic marker-based checks that use the cluster’s marker measurements to retain, replace, or reject the proposal. A proposal is marked clean when at least two positive markers meet pct_in ≥ 0.25 and logFC > 0.5 with no blocking negative marker (pct_in ≥ 0.25, logFC ≥ 1.0). Negative conflicts are classified as severe when pct_in ≥ 0.50, logFC ≥ 2.0, and pct_in − pct_out ≥ 0.05; advisory negative pairs (such as pericyte DCN/Dcn) return a conflict flag but are excluded from severe blocking. Downstream decision rules in the check layer block severe negative conflicts while allowing single-marker proposals or non-severe conflicts to be written with logged flags; rescue a uniquely supported subtype from marker measurements (e.g., specific-over-broad or immature-over-mature neutrophil) even after local abstention; and apply broad-type parent-to-child refinement, cytotoxic mixture interception, T-cell parent preservation under co-expressed CD4/CD8 support, and disambiguation for mucosal-associated invariant T (MAIT) cells, natural killer T (NKT) cells, and monocyte/platelet clusters. All benchmarks evaluate this full integrated pipeline (local 4B cell-type annotation model plus deterministic marker-based checks).

When an escalation endpoint (--escalate-url / ModelChain(escalate=…)) is configured, clusters for which the local 4B model abstains after margin gating are sent to the endpoint before deterministic marker-based checks are applied. The escalation model selects a label from the full species dictionary (233 human / 229 mouse names) or abstains. In offline mode, clusters abstained by the local model still undergo deterministic marker-based checks (which can rescue a uniquely supported subtype from marker measurements), and any remaining abstained clusters can stay blank, back off to a shared parent, or subcluster. Here we queried the OpenAI API alias gpt-5.2 (December 2026, temperature = 0.0, default non-reasoning mode; backend snapshot ID not logged; GPTCelltype used the same alias and temperature = 0.0). Because the URL is configurable and API keys are optional, escalation can also target an institution-hosted local server (e.g., vLLM or Ollama). Offline mode uses pinned GGUF SHA-256 checksums with zero outbound network calls; like GPTCelltype, escalation transmits only top-35 gene symbols and cluster summaries, not cell-level matrices.

#### Structured reporting and human-in-the-loop outputs

Every ata.run call returns a structured report dictionary (also saved as JSON via CLI --output alongside the annotated .h5ad and marker dotplot PDF). Each entry in report[“clusters”] records the marker score, local model proposal, marker-check outcome, final label, status, decision reason, review hints, and ontology fields (CL identifier, CL name, mapping type, and review status). Detailed per-round evidence (marker rankings, action margins, escalation outcomes, supporting/conflicting markers) is stored in report[“records”], and run-level software versions, dictionary/prompt digests, CL release, and GGUF SHA-256 checksums are stored in report[“provenance”]. Even offline without an external LLM, every cluster with Wilcoxon markers receives a generated enriched-gene prompt for manual LLM-assisted review (up to 20 top genes with pct_in, pct_out, logFC and up to 16 program markers at pct_in ≥ 0.5), ranked in report[“review”] with abstained (priority 0) and conflict/fallback (priority 1) clusters first. Finally, report[“annotation_code”] emits editable Scanpy Python code (drop_clusters, cluster2celltype, cluster_choices, fine_order, marker_dict) to rename, drop, or reorder labels and regenerate adata.obs[’celltype’], Uniform Manifold Approximation and Projection (UMAP), and dotplots.

### 2.4 Benchmark design, Cell Ontology scoring, and statistics

Prompt screening used the 14-dataset TME development cohort (162 judged clusters) and threshold selection used the 868-row validation split. Independent evaluation used 16 scRNA-seq and snRNA-seq datasets disjoint by dataset ID (zero dataset_id overlap with all 362 corpus datasets) in two waves on locked v0.2.8 (commit fd72202) with no weight, prompt, rule, or threshold changes: an initial nine-dataset cohort (six healthy human scRNA-seq datasets: Hao et al. peripheral blood mononuclear cell (PBMC) P1/P8 [3], Tabula Sapiens lung TSP2/TSP14 and liver TSP19/TSP14 [37], n = 83; three mouse tissues: post-influenza lung [38], chow-control liver [39], and skeletal muscle snRNA-seq [40], n = 38), then seven complex datasets (three human TMEs: lung adenocarcinoma KNUH22, oropharyngeal squamous cell carcinoma (SCC) HN481, breast carcinoma D0, n = 49; two inflammatory tissues: Crohn ileum p026, psoriasis skin Psor3, n = 32; two human organ snRNA-seq: lung D046, kidney cortex control_3, n = 33). Tissue panels were passed for the 12 organ-specific datasets and omitted (tissue=None; 55-entry human core dictionary) for PBMC P1/P8, HN481, and D0. Of 249 Leiden clusters, 235 had ≥50% mapped author cells and were judged; the 14 unjudged mouse clusters (lung 7, liver 4, muscle 3) were not low-quality or mixed, but unmatched when mapping CELLxGENE labels/CL IDs to mouse dictionary names—newer CL:4028xxx lung terms (CAP1, CAP2, AF1), broad secretory/DC labels, specialized muscle nuclei/adipocytes, and two upstream CELLxGENE liver CL mislabels (Supplementary Table S5).

Cluster ground truth was derived from per-cell author annotations mapped to canonical dictionary/CL labels: a cluster’s reference is its most frequent mapped author label (ties left unjudged), and only clusters with ≥50% mapped author cells were judged (235/249). Cluster purity is the fraction of all cells in the cluster carrying that reference label, so mixed-lineage clusters have low purity (e.g., <0.70, Fig. 4c). Predictions were scored along directed is_a edges of the Cell Ontology DAG, defining Cell Ontology DAG accuracy (CL-Right) as Exact (0 hops) plus Finer (strict CL descendant) and Coarser (strict CL ancestor, bounded in practice by dictionary granularity rather than CL:0000000). Because CL-Right accepts broad ancestors as Coarser, Exact (0 hops) and full Ex / Fin / Crs counts are always reported alongside CL-Right (Tables 1–2, Fig. 4b). Selective CL-DAG precision among named clusters is CL-Right / (CL-Right + Wrong), excluding abstentions.

**Table 1.**
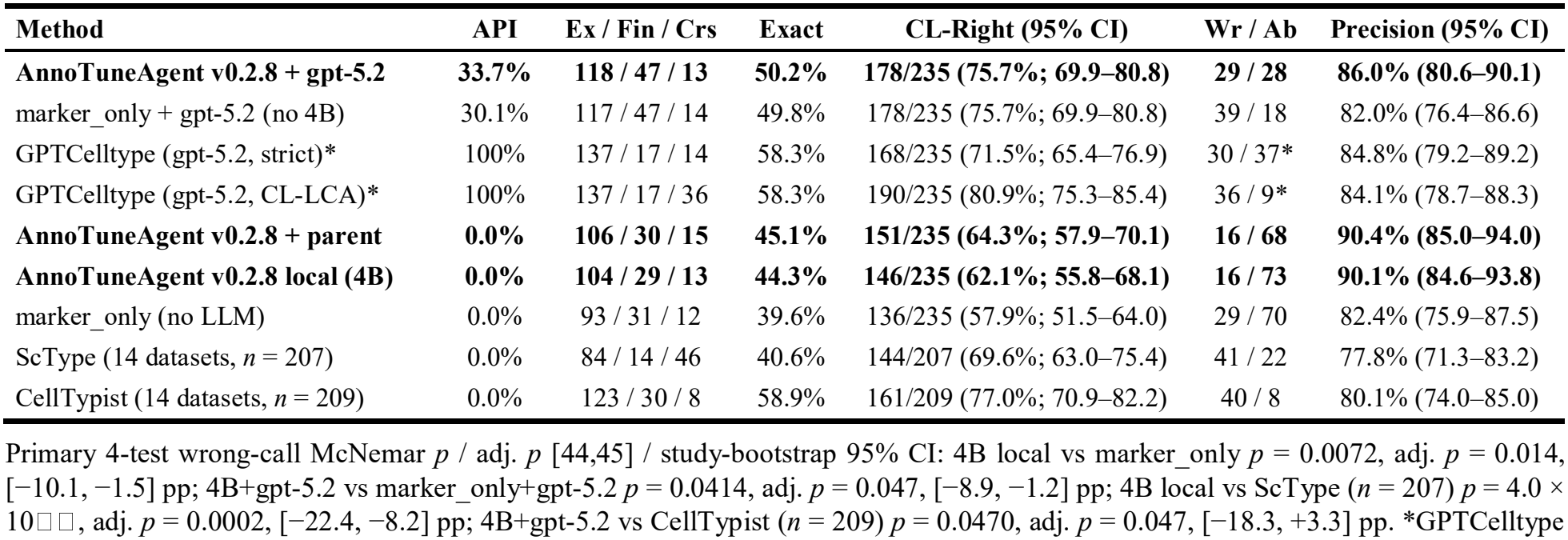
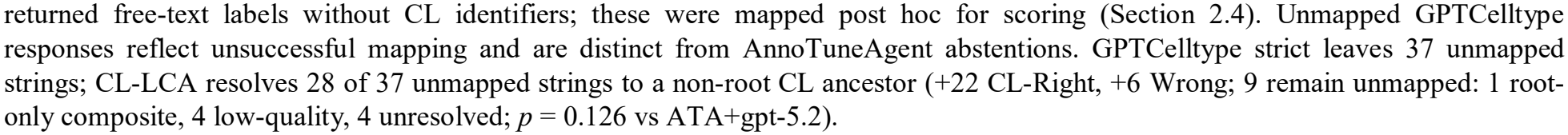
Sixteen-dataset benchmark across five biological cohorts (6 healthy human, 3 mouse, 3 human TME, 2 inflammatory, 2 human snRNA-seq; 235 judged clusters, full CL DAG scoring, Wilson 95% CIs [**43]; GPTCelltype scores derived by post hoc mapping of free-text labels).**

**Table 2.**
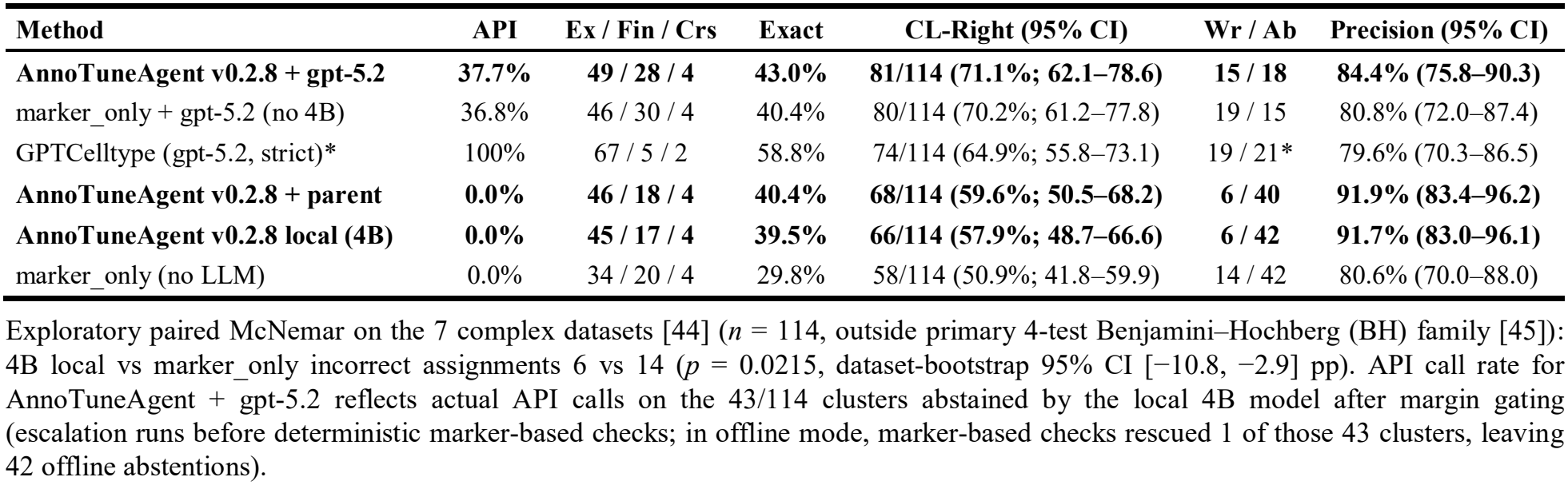
Exploratory subgroup breakdown on the seven complex disease, TME, and human organ snRNA-seq datasets (3 TME + 2 inflammatory + 2 human snRNA-seq; *n* = 114 judged clusters; GPTCelltype scores derived by post hoc mapping of free-text labels).

External baselines ran with official defaults: CellTypist [2] (majority_voting=True; native models on 13 datasets—Human_Lung_Atlas [41], Healthy_Human_Liver and Healthy_Mouse_Liver [42], plus six registry models from https://www.celltypist.org/models: Immune_All_Low, Cells_Human_Tonsil, Cells_Adult_Breast, Cells_Intestinal_Tract, Adult_Human_Skin, and Nuclei_Lung_Airway— Model.convert() for mouse lung, unavailable for mouse muscle and human kidney), SingleR [1] (celldex::MouseRNAseqData() on the three mouse tissues), ScType [7] (14/16 datasets; breast and skin absent from ScTypeDB), and official GPTCelltype [18] with gpt-5.2. The internal marker_only baseline runs the identical dictionary, marker scoring, candidate ranking, and deterministic marker-based checks without an LLM; marker_only + gpt-5.2 routes marker_only abstentions to the same gpt-5.2 endpoint. Because GPTCelltype emits free-text names without CL IDs, its raw outputs were normalized post hoc to dictionary names using the same case-insensitive species/tissue dictionary and curated synonym lookup applied to CellTypist and ScType (355 entries with explicit context for the six context-dependent strings; Supplementary Table S1), then mapped to CL IDs for DAG scoring. Unmapped GPTCelltype responses reflect unsuccessful post hoc mapping rather than intentional abstention. A secondary CL lowest common ancestor (CL-LCA) sensitivity analysis across all 16 datasets split composite strings on slashes, commas, or ‘or’ and scored their non-root common ancestor; GPTCelltype CL and Exact scores therefore depend on post hoc mapping rather than native ontology output.

Statistical inference used Wilson 95% CIs [43], two-sided exact paired McNemar tests [44] with Benjamini–Hochberg false discovery rate (FDR) correction [45] across the four primary all-data wrong-call comparisons (adj. p; unadjusted p for single or exploratory comparisons, and Supplementary Table S4 for its two separate wrong-call comparisons), and 5,000-replicate cluster bootstraps at the dataset (16), donor (15, grouping TSP14 lung/liver), and study (12, grouping Hao PBMC and Tabula Sapiens) levels. For the fine-tuning ablation (Results 3.1), untuned Qwen3.5-4B (unsloth/Qwen3.5-4B-GGUF Q6_K, revision e87f1764, SHA-256 fdedd781…f66; llama.cpp build 13173 with -np 1 --no-cont-batching --no-cache-prompt) was run through the identical AnnoTuneAgent v0.2.8 pipeline, high_neg prompts, GBNF grammar, deterministic marker-based checks, and tissue settings across all 16 datasets at thresholds 0.75 and 0.0 and scored on the same 235 judged clusters. Re-running the original seven datasets reproduced 102/104 labels (margin r = 0.989; marker_only identical).

## 3. Results

### 3.1 Prompt sensitivity, risk–coverage gating, and fine-tuning attribution

On the 14-dataset TME development cohort (162 judged clusters, dictionary Exact + Parent scoring; Fig. 2a,b), early prompt-schema screening used the development threshold of 0.50. Dropping low-expression positive markers on an earlier development checkpoint raised accuracy from 50.6% to 52.5% (54.9% for high_only, *w* = 29 incorrect assignments) and increased mean action logit margins (0.771 → 0.905 → 1.171), whereas removing unmeasured markers reduced accuracy (48.8%). On the retrained final SFT checkpoint (top section of Fig. 2a), high_neg and high_only produced identical wrong counts (32 wrong; 89/162 [54.9%] vs 92/162 [56.8%] right), and high_neg was retained so explicit negative markers remain available to block cross-lineage calls (54.9% vs 43.2% for marker scoring alone, McNemar *p* = 0.0054). On the 999-row frozen test split (Fig. 2d), raising the action-margin threshold reduced selective exact error overall from 25.4% at 0.0 (77.9% coverage) to 23.6% at the locked default 0.75 (73.1% coverage) and 18.7% at 2.5 (49.1% coverage). Although selective exact error over all named clusters shifts modestly between 0.0 and 0.75 (−1.8 percentage points for a 4.8-point coverage reduction), locking 0.75 lifted mixed-cluster abstention recall by +9.9 percentage points (from 50.7% to 60.6%) while keeping combined overall exact accuracy essentially unchanged (73.6% vs 73.3%).

To isolate the effect of fine-tuning under identical high_neg prompts and GBNF constraints, we compared the released fine-tuned 4B annotation model against untuned Qwen3.5-4B on all 16 dataset-ID-disjoint benchmarks (249 clusters; 235 judged; Fig. 2c and Supplementary Table S4) at the default threshold (0.75) and with the action-margin threshold set to 0.0. At threshold 0.75, fine-tuning raised Exact accuracy from 28.9% to 44.3% (68/235 vs 104/235; McNemar *p* = 1.2 × 10) and CL-Right from 42.6% to 62.1% (100/235 vs 146/235; *p* = 4.6 × 10), and reduced incorrect assignments from 25 to 16 (*p* = 0.064; selective precision 80.0% vs 90.1%). The untuned model also abstained more often (46.8% vs 31.1% of judged clusters). At threshold 0.0, the untuned model named 172/235 judged clusters but made 41 incorrect assignments, compared with 16 for the fine-tuned model at 0.75 (162/235 named; *p* = 1.3 × 10). Relative to marker scoring alone, the untuned model at 0.75 had lower CL-Right (42.6% vs 57.9%; *p* = 3.1 × 10) and a similar number of incorrect assignments (25 vs 29; *p* = 0.52).

### 3.2 Sixteen-dataset benchmark across five biological cohorts

Across all 16 dataset-ID-disjoint benchmarks (249 clusters; 235 judged; Fig. 3 and Table 1), offline AnnoTuneAgent local (4B annotation model + deterministic marker-based checks, 0% API) assigned labels to 66.3% of all clusters (165/249) and 68.9% of judged clusters (162/235), returning CL IDs directly without post hoc mapping. At comparable coverage to marker_only (70.2%, 165/235; same deterministic marker-based checks), offline 4B cut incorrect assignments from 29 to 16 (−44.8%, McNemar p = 0.0072, adj. p = 0.014; −5.5 percentage points, dataset CI [−9.5, −1.4], donor CI [−9.4, −1.7], study CI [−10.1, −1.5]) and raised Exact (44.3% vs 39.6%) and overall CL-Right (62.1% vs 57.9%; ontology-compatible CL-DAG precision among named clusters 90.1% vs 82.4%). Under the same selective Exact metric used on the frozen test split, selective Exact error was 35.8% (58/162 non-exact among named calls: 42 [25.9%] CL-compatible Finer/Coarser and 16 [9.9%] CL-Wrong) versus 23.6% on frozen test, reflecting granularity shifts and unseen-cohort generalization; selective ontology-compatible error was 9.9% (16/162) versus 21.4% on frozen test (which includes 26.5% gold-abstain rows). Offline 4B also reduced incorrect assignments versus ScType across its 14 covered datasets (13 vs 41, n = 207, p = 4.0 × 10, adj. p = 0.0002, study CI [−22.4, −8.2]). Offline parent backoff lifted CL-Right to 64.3% (151/235; 16 wrong, 90.4% precision). The error reduction persisted on clusters with reviewed exact CL references (n = 167/235, excluding 68 clusters relying on proposed CL entries: 10 vs 19 wrong, p = 0.0225; precision 91.9% vs 83.9%) and on high-purity clusters (purity ≥ 0.70, n = 192/235: 14 vs 24 wrong, p = 0.0309). Per-dataset accuracy, distribution of annotation outcomes, and purity stratification (Fig. 4a–c) show that offline 4B concentrated abstention on low-purity clusters (<0.70, n = 43: 46.5% abstained, 4.7% wrong [2/43]) while lowering abstention to 27.6% on high-purity clusters (7.3% wrong vs 12.5% for marker_only).

**Figure 3.**
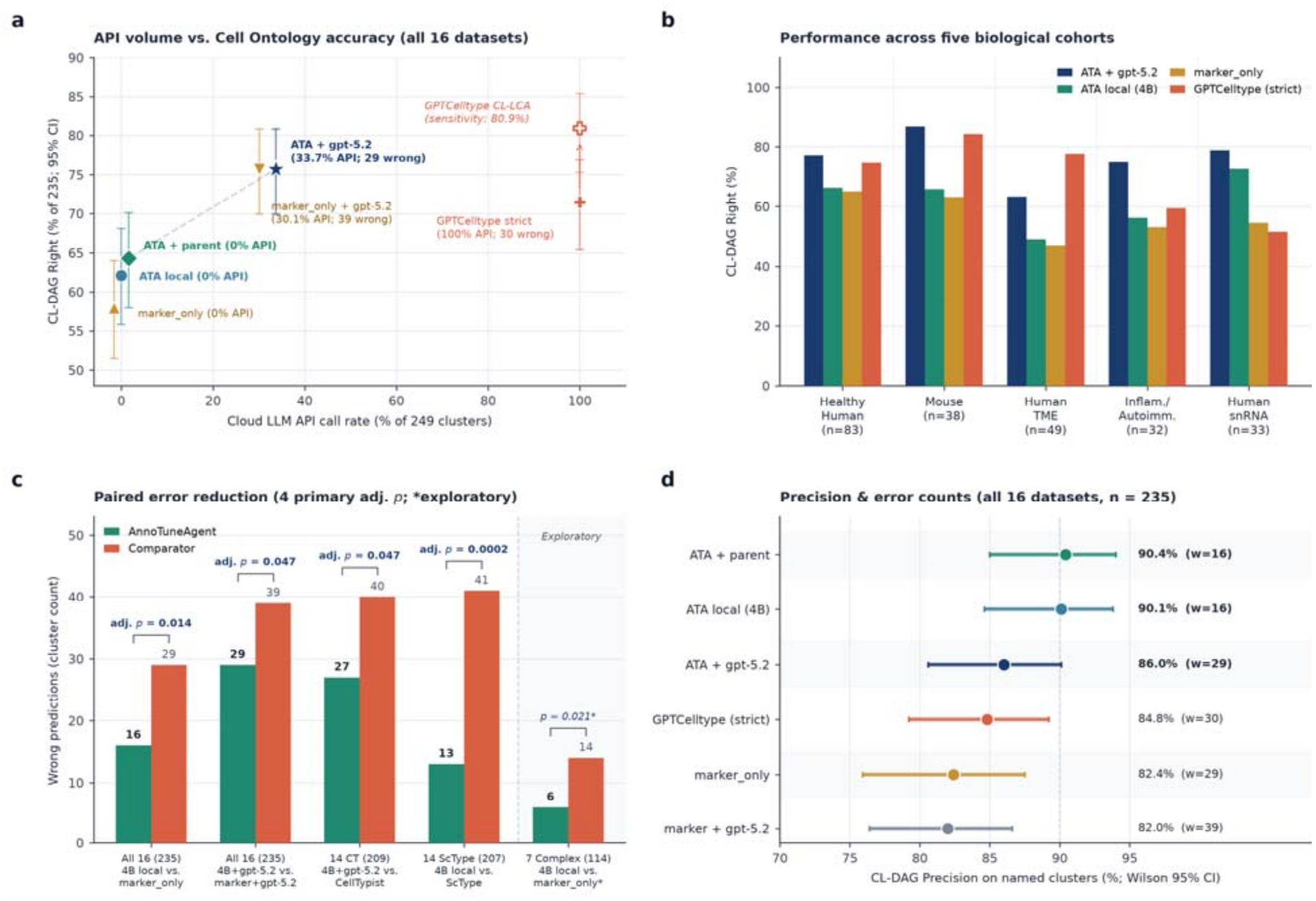
Sixteen-dataset benchmark scored on the full Cell Ontology DAG (249 clusters, 235 judged). **a**, API volume vs accuracy (CL-Right with Wilson 95% CIs [43]; ATA = AnnoTuneAgent v0.2.8; hollow marker shows GPTCelltype CL-LCA sensitivity at 80.9%; all GPTCelltype scores are based on post hoc mapping of its free-text labels to CL). **b**, CL-Right across five cohorts: healthy human scRNA-seq (*n* = 83), mouse (*n* = 38), human TME (*n* = 49), inflammatory disease (*n* = 32), and human organ snRNA-seq (*n* = 33). **c**, Paired wrong-call comparisons showing adj. *p* values across the four primary all-data McNemar tests [44] and the exploratory seven-complex subgroup (\**p* = 0.021). **d**, CL-DAG precision on named clusters (Wilson 95% CIs) and wrong counts (w). adj. *p*, Benjamini–Hochberg-adjusted exact McNemar *p* across the four primary comparisons [45]; *p*, unadjusted exact McNemar *p* (single or exploratory comparisons).

Cohort stratification revealed where the local 4B cell-type annotation model adds value (Fig. 3b, Table 2). On the initial nine-dataset cohort (six healthy human and three mouse tissue datasets, n = 121), top-12 candidate recall reached 92.6% for exact reference labels (112/121) and 95.0% for CL-related labels (115/121). On healthy human scRNA-seq (n = 83), offline 4B and marker_only made the same number of incorrect assignments (8 vs 8; CL-Right 55 vs 54). Gains concentrated in mouse tissues (2 vs 7 wrong) and the seven complex disease, TME, and human snRNA-seq datasets (exploratory subgroup, n = 114: 6 vs 14 wrong, p = 0.0215, dataset CI [−10.8, −2.9]; Exact 39.5% vs 29.8%; precision 91.7% vs 80.6%). In human organ snRNA-seq (n = 33), offline 4B reached 72.7% CL-Right with 1 wrong call (96.0% precision), compared with marker_only (54.5%) and post hoc mapped GPTCelltype (51.5%, 10 wrong). In the three human TMEs (n = 49), omitting --tissue on HN481 and D0 restricted candidate generation to the 55-entry human core dictionary (excluding organ-specific epithelial/malignant entries). Under this condition, offline 4B abstained on 24/49 TME clusters (13 tumor epithelial) and made 1 wrong call (24/49 CL-Right, 96.0% precision); AnnoTuneAgent + gpt-5.2 reached 63.3% CL-Right (31/49), and mapped GPTCelltype labels reached 77.6% (38/49).

With selective gpt-5.2 escalation (33.7% API, 84/249 total clusters; local abstention 73/235 = 31.1% on judged clusters), AnnoTuneAgent + gpt-5.2 and marker_only + gpt-5.2 (30.1% API, 75/249) reached the same CL-Right (178/235, 75.7%), while the local annotation stage yielded 10 fewer incorrect assignments and 10 additional abstentions (29 wrong / 28 abstained vs 39 wrong / 18 abstained; coverage 88.1% vs 92.3%; McNemar *p* = 0.0414, adj. *p* = 0.047, study CI [−8.9, −1.2]; precision 86.0% vs 82.0%; Fig. 3c,d). In both local and hybrid modes, assigned labels were reported with CL identifiers in a common output format. Full-cloud GPTCelltype (100% API), used as a reference comparator, returned free-text labels only. After post hoc mapping, its Exact accuracy was 58.3%, compared with 50.2% for AnnoTuneAgent + gpt-5.2, and strict CL-Right was 71.5% (168/235; 30 wrong, 37 unmapped: 4 low-quality, 29 composite/descriptive, 4 unresolved; *p* = 0.260 vs hybrid). A further post hoc analysis of all 37 unmapped clusters via non-root CL-LCA yielded 80.9% CL-Right for GPTCelltype (190/235, 95% CI 75.3–85.4%; 36 wrong, 9 unmapped; *p* = 0.126 vs hybrid; Table 1). Across the 14 CellTypist-covered datasets (*n* = 209), CellTypist had higher Exact accuracy (58.9% vs 49.8%; CL-Right 77.0% vs 75.1%, *p* = 0.627), while AnnoTuneAgent + gpt-5.2 made fewer incorrect assignments at the cluster level (27 vs 40, *p* = 0.0470, adj. *p* = 0.047), though cross-study variance was wide (study CI [−18.3, +3.3]).

### 3.3 Mouse tissues with native SingleR and CellTypist baselines

Across the three mouse tissues (n = 38; Fig. 4d and Table 3), AnnoTuneAgent + gpt-5.2 reached 86.8% CL-Right (33/38, 95% CI 72.7–94.2%; 3 wrong, 91.7% selective CL-DAG precision), compared with 84.2% for GPTCelltype strict after post hoc mapping (32/38), 68.4% for ScType (26/38, 6 wrong), 65.8% for offline AnnoTuneAgent local (25/38, 2 wrong, 92.6% selective CL-DAG precision), and 57.9% for native mouse SingleR (22/38, 15 wrong, 59.5% selective precision). In mouse lung (n = 14), ScType reached 71.4% CL-Right (10/14, 35.7% Exact), offline 4B, CellTypist (Model.convert()), and SingleR scored 64.3% (9/14), and selective gpt-5.2 escalation reached 85.7% (12/14, *p* = 0.375 vs CellTypist). In mouse liver (n = 11), native CellTypist, GPTCelltype, and AnnoTuneAgent + gpt-5.2 all reached 100% CL-Right. In mouse skeletal muscle snRNA-seq (n = 13), where CellTypist has no model and SingleR misassigned fast myonuclei as cardiomyocytes (23.1% CL-Right), AnnoTuneAgent + gpt-5.2 and GPTCelltype both reached 76.9% CL-Right (1 vs 3 wrong; GPTCelltype higher on Exact, 76.9% vs 61.5%).

**Figure 4.**
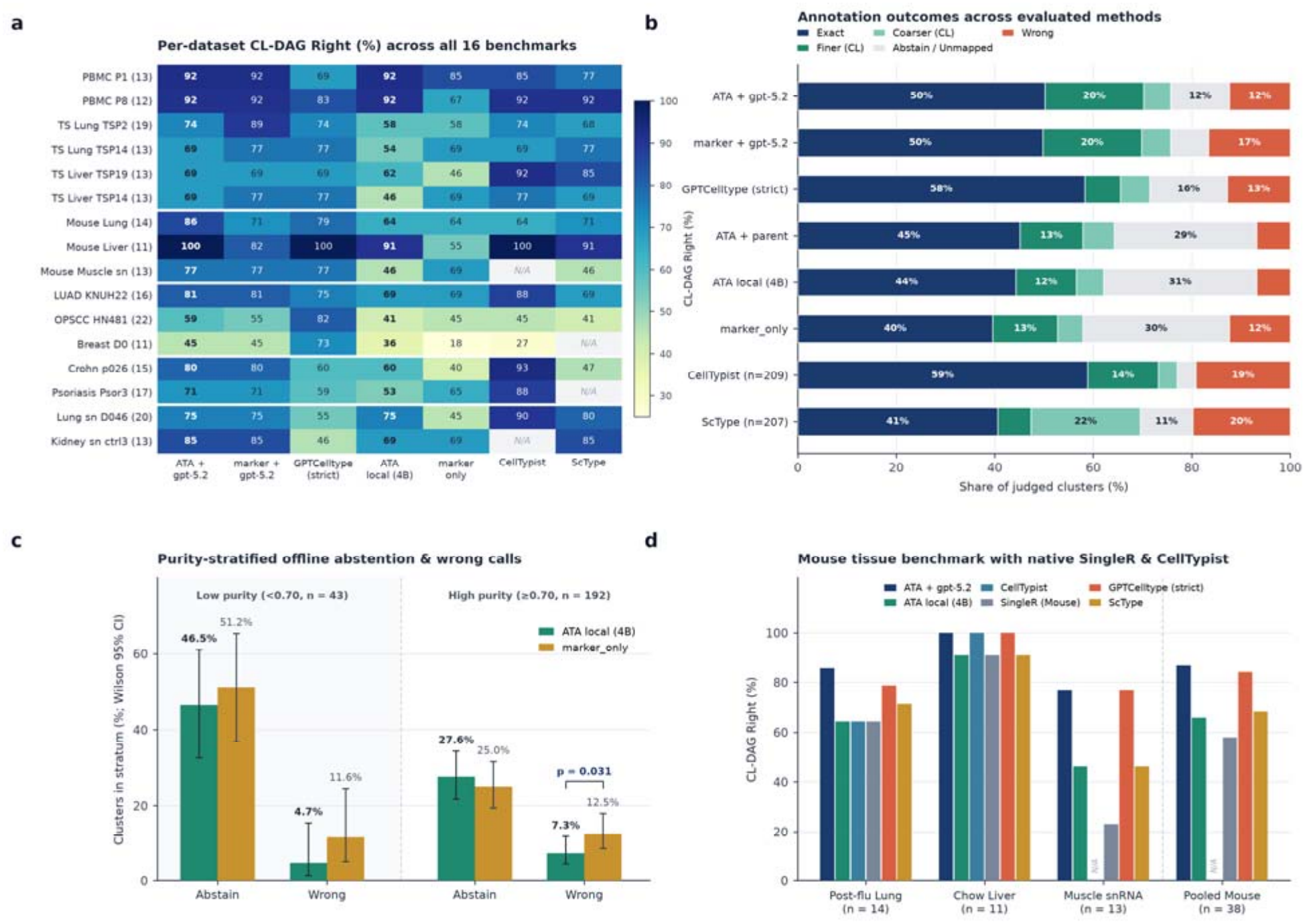
Per-dataset performance, distribution of annotation outcomes, purity-stratified behavior, and mouse tissue benchmark. a, Per-dataset CL-Right (%) across all 16 benchmarks grouped by cohort (bold numbers highlight AnnoTuneAgent [ATA] columns; N/A denotes unavailable models or tissue panels for CellTypist and ScType). b, Full distribution of annotation outcomes (Exact, Finer, Coarser, Abstain/Unmapped, Wrong) across all evaluated methods on the 235 judged clusters. c, Offline abstention and wrong-call rates stratified by cluster purity (low purity <0.70, n = 43 vs. high purity ≥0.70, n = 192; McNemar *p* = 0.031 on high-purity incorrect assignments; error bars show Wilson 95% CIs [43]). d, Mouse tissue benchmark (n = 38) comparing AnnoTuneAgent with native mouse SingleR, CellTypist, GPTCelltype (strict, post hoc CL mapping), and ScType. adj. *p*, Benjamini–Hochberg-adjusted exact McNemar *p* across the four primary comparisons [45]; *p*, unadjusted exact McNemar *p* (single or exploratory comparisons) [44].

**Table 3.** Mouse tissue benchmark (38 judged clusters) including native mouse SingleR (MouseRNAseqData) and CellTypist under full CL DAG scoring; GPTCelltype scores derived by post hoc mapping of free-text labels.

| **Mouse dataset (n)** | **ATA + gpt-5.2** | **ATA local (0% API)** | **CellTypist** | **SingleR (Mouse)** | **GPTCelltype (strict)\*** | **ScType** |
|---|---|---|---|---|---|---|
| Post-influenza lung (14) | 71.4% Ex / 85.7% CL | 50.0% Ex / 64.3% CL | 50.0% Ex / 64.3% CL (convert) | 14.3% Ex / 64.3% CL | 64.3% Ex / 78.6% CL | 35.7% Ex / 71.4% CL |
| Chow liver (11) | 54.5% Ex / 100% CL | 45.5% Ex / 90.9% CL | 81.8% Ex / 100% CL (native) | 63.6% Ex / 90.9% CL | 63.6% Ex / 100% CL | 54.5% Ex / 90.9% CL |
| Muscle snRNA (13) | 61.5% Ex / 76.9% CL (1 wr) | 46.2% Ex / 46.2% CL (0 wr) | N/A (0/61 models) | 23.1% Ex / 23.1% CL (9 wr) | 76.9% Ex / 76.9% CL (3 wr) | 15.4% Ex / 46.2% CL |
| **Pooled mouse (38)** | **63.2% Ex / 86.8% CL (3 wr)** | **47.4% Ex / 65.8% CL (2 wr)** | **N/A (2/3 tissues)** | **31.6% Ex / 57.9% CL (15 wr)** | **68.4% Ex / 84.2% CL (4 wr)** | 34.2% Ex / 68.4% CL (6 wr) |

### 3.4 Runtime, memory, and API volume

On one NVIDIA RTX 2080 SUPER (∼4.5 GB peak VRAM for Q6_K), warm-cache runtime across all 16 datasets (249 clusters) totaled 275.2 s (1.11 s/cluster) offline—excluding a ∼114 s cold startup—and 382.2 s (1.53 s/cluster) with selective gpt-5.2 escalation (84 calls, <$0.10), versus ∼110 s and ∼$0.25 for 100%-cloud GPTCelltype (249 calls). On a single graphics processing unit (GPU), local-first execution is therefore slower than parallel cloud calls and single-study fee differences are small; its practical value lies in offline/restricted-network deployment, pinned-weight reproducibility, direct single-label CL output, and two-thirds fewer external API calls at atlas scale. The combined effects of preprocessing with AmbiDose v0.6.6 and Scrublet were evaluated on Kang et al. [46] PBMC data and in a 0%–20% ambient RNA stress test (Supplementary Note S2 and Supplementary Fig. S1).

## 4. Discussion

AnnoTuneAgent connects raw count matrices to CL-linked annotations with supporting evidence for review in three Python calls while recording uncertainty explicitly (Table 4). Across 16 held-out datasets, adding the locally fine-tuned 4B annotation model to the deterministic marker-based checks cut incorrect assignments nearly in half at comparable offline coverage (16 vs 29, adj. p = 0.014, study CI [−10.1, −1.5]), with gains concentrated in mouse, TME, inflammatory, and snRNA-seq datasets rather than healthy human scRNA-seq. With selective escalation (33.7% of all 249 clusters), the local annotation stage reduced errors relative to marker_only + gpt-5.2 (29 vs 39, adj. p = 0.047) with 10 fewer incorrect assignments and 10 additional abstentions.

**Table 4.** Feature comparison of AnnoTuneAgent v0.2.8 with representative single-cell and spatial annotation tools.

| **Tool** | **Category** | **Venue (year)** | **Local / offline** | **Dictionary / CL ID** | **Uncertainty / abstention mechanism** | **Key distinction** |
|---|---|---|---|---|---|---|
| SingleR [1] | Reference | Nat. Immunol. (2019) | Yes | Atlas-bound | Pruned scores | Spearman correlation to matched reference atlas |
| CellTypist [2] | Reference | Science (2022) | Yes | Model-bound | No | Logistic regression on tissue-specific models |
| ScType [7] | Marker | Nat. Commun. (2022) | Yes | Database-bound | Low-score unknown | Specificity-weighted linear marker scoring |
| GPTCelltype [18] | Cloud LLM | Nat. Methods (2024) | No (100% API) | No (free text) | Unstructured | Free-text output; post hoc mapping needed for CL IDs |
| AnnDictionary [19] | LLM | Nat. Commun. (2025) | Backend-dep. | No | No | Zero-shot LLM wrapper on top differentially expressed (DE) genes |
| LICT [20] | Cloud LLM | Commun. Biol. (2025) | No (API) | No | Reliability score | Post hoc marker reliability check on cloud LLMs |
| CASSIA [22] | Multi-agent LLM | Nat. Commun. (2026) | Yes (Ollama/vLLM) or API | No | Confidence score | Multi-agent reasoning with local or API backends |
| mLLMCelltype [23] | Consensus LLM | Commun. Biol. (2026) | Cloud / OpenRouter | No | Consensus score | Multi-LLM consensus voting across API models |
| CellReasoner [24] | Local LLM | J. Genet. Genomics (2026) | Yes (7B/32B) | No (free text) | No | Per-cell chain-of-thought without grammar lock |
| NanoCellAnnotator [25] | Local LLM (spatial) | bioRxiv (2026) | Yes (lightweight) | Predefined label set | Confidence score | Constrained local LLM for spatial transcriptomics |
| **AnnoTuneAgent v0.2.8** | **Hybrid local LLM + rules** | **This work** | **Yes (4B, Q6_K)** | **GBNF ≤12 + CL ID** | **Margin-gated (≥0.75)** | **Native CL IDs + auditable report + adjustment code** |

Compared with full-cloud GPTCelltype—whose free-text labels required post hoc mapping to CL for scoring—the trade-off is structural rather than raw-data privacy (both send only marker summaries to cloud APIs) or single-study cost: mapped GPTCelltype achieved higher Exact accuracy (58.3% vs 50.2%) and 80.9% CL-Right under CL-LCA, whereas AnnoTuneAgent outputs single-label CL IDs directly and finishes two-thirds of clusters offline under pinned GGUF weights, protecting reproducibility against cloud model drift (the backend snapshot behind the gpt-5.2 alias was not logged). Where native same-species models exist, CellTypist led on exact subtypes (58.9% vs 49.8%) but made more TME errors and lacked adult human kidney and mouse skeletal muscle models. In practice, stored decision records support auditable human-in-the-loop triage even offline: users can retain the two-thirds of clusters named locally at 90.1% selective CL-DAG precision, adjudicate flagged clusters via generated review prompts in report[“review”], and apply edits through report[“annotation_code”]—or point --escalate-url to an institution-hosted local server (vLLM/Ollama) under strict data governance.

Four practical boundaries guide deployment and future work. First, omitting --tissue on pan-cancer TMEs restricts candidates to the 55-entry human core dictionary without organ-specific epithelial/malignant entries, which may have contributed to the 24/49 TME abstentions and lower hybrid recall versus mapped GPTCelltype; passing --tissue is recommended for organ studies, and core-dictionary expansion or automatic panel detection are priorities for future development. Second, fine subtype discrimination remains the principal limitation: offline Exact accuracy was 44.3% (31.1% judged abstention) despite 92.6% exact (112/121) and 95.0% CL-related (115/121) top-12 recall on the initial nine-dataset cohort. Third, all evaluations tested the integrated 4B model plus deterministic marker-based checks; ablating individual marker-check heuristics and auditing the 72 proposed dictionary CL mappings remain priorities. Fourth, dataset-ID disjointness does not exclude shared multi-organ atlases (e.g., Tabula Sapiens) or LLM pretraining exposure to marker literature.

## 5. Conclusions

AnnoTuneAgent shows that reliable selective annotation—combining a quantized 4B local annotation model, GBNF candidate constraints, margin-gated abstention, and deterministic marker-based checks— assigns labels to two-thirds of scRNA-seq and snRNA-seq clusters offline (66.3% all; 68.9% judged) at 90.1% selective CL-DAG precision (62.1% overall CL-Right; 44.3% Exact), cutting errors nearly in half versus heuristic marker scoring. Selective escalation preserves direct single-label output linked to CL identifiers and cuts API calls by two-thirds, matching marker_only + gpt-5.2 on CL-Right (75.7%) with fewer incorrect assignments while trailing post hoc CL-LCA-mapped GPTCelltype by 5.2 percentage points. In three Python calls, users move from raw counts to ontology-linked annotations, prioritized review prompts, and editable relabeling code.

## 6. Data and code availability

AnnoTuneAgent v0.2.8 is distributed under the Apache-2.0 license at https://github.com/leelieber2025/AnnoTuneAgent (tag v0.2.8, commit fd72202), with Q6_K weights (Qwen3.5-4B-annotune.Q6_K.gguf) hosted at https://huggingface.co/lieberlee/annotune-qwen3.5-4b-gguf. The source code of the AnnoTuneAgent v0.2.8 software release is archived on Zenodo at https://doi.org/10.5281/zenodo.24092828. The supplementary tables in this manuscript provide the 355-entry external mapping table with species/tissue context (Supplementary Table S1), per-cluster predictions across all 16 datasets (Supplementary Table S2), the complete 362-dataset train/validation/test split inventory (Supplementary Table S3), the 16-dataset untuned-4B ablation results (Supplementary Table S4), and the breakdown of the 14 unjudged mouse clusters (Supplementary Table S5). All 16 benchmark datasets are public: Hao et al. human PBMC P1/P8 (GSE164378 [3]); Tabula Sapiens human lung TSP2/TSP14 and liver TSP19/TSP14 [37] (CELLxGENE [32]); Niethamer et al. mouse post-influenza lung (CELLxGENE 7bd324ca-6071-4e7a-831f-7ad974c3cfaa [38]); Zhang et al. mouse chow-control liver (CELLxGENE e0ed3121-4cd3-4773-8764-831f9b8e9ab2 [39]); Ham et al. mouse innervated skeletal muscle snRNA-seq (CELLxGENE b69ec11e-bab4-4e12-8c52-0028fc3c2ed3 [40]); lung adenocarcinoma KNUH22 (CELLxGENE 229e74ee-9b3e-4ab2-bddb-9eccbac85b48; DOI 10.1186/s40164-025-00740-6); oropharyngeal SCC HN481 (CELLxGENE 9d06247c-6bc3-46b6-be70-5da7ba205957; DOI 10.1186/s12943-024-02191-9); invasive breast carcinoma D0 (CELLxGENE 5466ce85-7f19-49e2-9a1b-54646bb84708; DOI 10.1101/2024.11.01.621259); Crohn disease ileum p026 (CELLxGENE 1c50a768-ad69-4aa8-9f68-5891c1c9c4be; DOI 10.7554/eLife.91792); psoriasis vulgaris skin Psor3 (CELLxGENE 75eae05f-4f07-4518-a434-ea0a0d7ac616; DOI 10.1038/s41419-021-03724-6); human lung snRNA-seq D046 (CELLxGENE 92167705-4b81-4c4b-a0b5-abe08910415e; DOI 10.7554/eLife.62522); and human kidney cortex snRNA-seq control_3 (CELLxGENE 01a8c684-c327-47a2-ba8c-adb0892c4c76; DOI 10.1038/s41467-021-22368-w).

## Author contributions

Z.L. conceived the study, developed AnnoTuneAgent, trained and benchmarked the models, and wrote the manuscript. A.W.J. edited the manuscript. S.L. implemented the software.

