## Supplementary Information for "AnnoTuneAgent: reliable local-first cell-type annotation with selective cloud escalation"

Supplementary Table S1. External baseline raw-label to canonical dictionary mapping table across all 16 datasets (355 entries with explicit species/tissue context; supplementary_label_mapping.tsv).

**Supplementary Table S2.** Per-cluster ground truth, purity, and full Cell Ontology DAG predictions across all 235 judged clusters from the 16 datasets (supplementary_cluster_predictions_all16.tsv; column prefix v15final_* corresponds to AnnoTuneAgent v0.2.8).

Supplementary Table S3. Complete dataset ID inventory across all 362 training (276), validation (37), frozen-test (35), and TME-development (14) datasets for zero-overlap verification (supplementary_dataset_splits.tsv). The inventory contains 362 dataset IDs: 197 CELLxGENE UUIDs [32] (125 training, all 37 validation, and all 35 frozen-test datasets), 68 GEO/ArrayExpress TME-atlas accessions (54 training and all 14 TME-development datasets), and 97 training-only local public-atlas entries (56 base, 31 backfill, and 10 synthetic cross-lineage mixture entries derived from 67 unique public .h5ad studies). The validation and frozen-test sets consist exclusively of CELLxGENE datasets, and the TME development set consists exclusively of GEO/ArrayExpress accessions; local-atlas entries appear only in training, and no dataset ID crosses splits.

Supplementary Table S4. Untuned versus fine-tuned Qwen3.5-4B ablation on all 16 dataset-ID-disjoint benchmarks (235 judged clusters, full CL DAG scoring): overall outcomes and per-dataset breakdown.

Supplementary Table S5. The 14 mouse benchmark clusters with <50% mapped author cells, with cluster IDs and the label-mapping reason for each.

#### Supplementary Note S1. Verbatim local annotation-model system prompt (schema v10.1)

"You annotate one single-cell RNA-seq cluster. Reply with JSON only: {\"action\": \"retest\", \"names\": [\"<exact name from dictionary_hits>\"]} or {\"action\": \"escalate\", \"names\": []}. dictionary_hits is in shuffled order. Each gene in top_genes has logfc, pct_in (fraction of cells in cluster), and pct_out (fraction in other cells). For each candidate in dictionary_hits: pos_hit lists enriched positive markers; low_pos lists low-detection but specific positive markers (low pct_in, very low pct_out); absent_pos lists core positive markers that are expressed elsewhere in this sample (pct_out high) yet absent/depleted in this cluster; neg_high lists strongly expressed blocking negative markers; neg_low lists mildly enriched negative markers. Choose the most specific supported type when its positive markers are specific and key lineage markers are not absent or blocked. If fine-grained markers are absent_pos or ambiguous but a parent type in dictionary_hits is clearly supported, choose the parent type. If evidence is conflicting, mixed, or insufficient, reply escalate instead of guessing."

Under the default high_neg evidence mode, the JSON user payload supplies species, optional tissue/suspension context, top_genes (up to 35 Wilcoxon markers with logfc, pct_in, pct_out), and shuffled dictionary_hits (≤12 candidates with pos_hit, unmeasured_pos, neg_high, and neg_low; low_pos and absent_pos are included as empty lists).

#### Supplementary Note S2. Upstream combined preprocessing effects with AmbiDose v0.6.6 and Scrublet

In an exploratory preprocessing evaluation pairing ambient RNA decontamination (AmbiDose v0.6.6, an independent open-source tool by the author) with Scrublet [28] doublet filtering, AmbiDose + Scrublet on Kang et al. [46] demuxlet PBMC (Supplementary Fig. S1a) achieved 100% cluster precision, raised cell-weighted accuracy from 66.7% to 76.9% (cluster Exact 27.8% → 33.3%), and halved singlet false-positive removal. Across four out-of-domain datasets spiked with 0%–20% uniform ambient RNA (Supplementary Fig. S1b,c), raw negative-marker detection (pct_in ≥ 25%) rose from 23 to 58 hits, whereas AnnoTuneAgent's logFC ≥ 1.0 gate held neg_high hits at 6 → 6 → 5; under heavy 20% ambient contamination where Leiden clustering collapsed (47 → 41 clusters), upstream AmbiDose restored clustering (50 clusters), precision (72.4% → 79.4%), and Exact accuracy (22.0% → 34.0%).

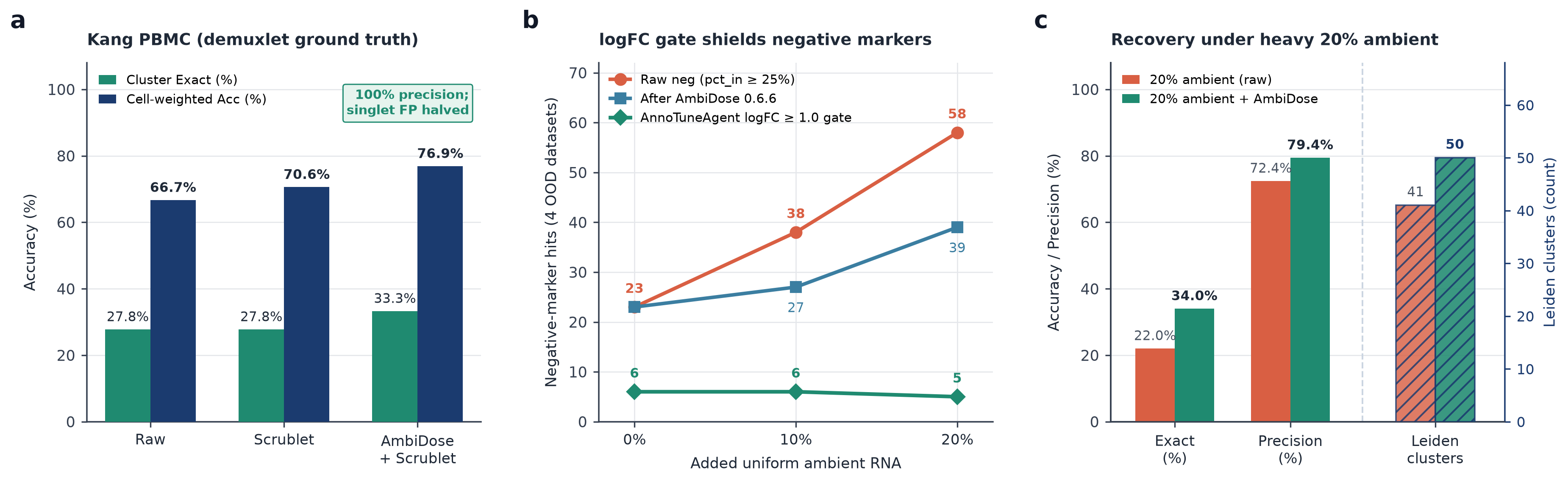

**Supplementary Figure S1.** Upstream combined preprocessing effects with ambient RNA removal (AmbiDose v0.6.6) and doublet filtering (Scrublet [28]). a, Kang et al. [46] demuxlet PBMC benchmark showing cell-weighted accuracy gain (66.7% → 76.9%), cluster Exact gain (27.8% → 33.3%), 100% precision, and halved singlet false-positive removal. b, 0%–20% uniform ambient RNA stress test across four out-of-domain datasets showing AnnoTuneAgent's logFC ≥ 1.0 gate keeps neg_high hits at 6 → 6 → 5 despite raw pct_in ≥ 25% inflation (23 → 38 → 58). c, Under severe 20% ambient contamination, upstream AmbiDose restores Leiden clustering (41 → 50 clusters), precision (72.4% → 79.4%), and Exact accuracy (22.0% → 34.0%).

### Supplementary Tables

**Supplementary Table S1. External baseline raw-label to canonical dictionary mapping table across all 16 datasets, applied post hoc before ontology scoring (355 entries with explicit species/tissue context; source: supplementary_label_mapping.tsv).**

| **Method** | **Raw label** | **Canonical dictionary label** | **Context** |
| --- | --- | --- | --- |
| celltypist | AT0 | — | shared |
| celltypist | AT1 | pulmonary alveolar type 1 cell | shared |
| celltypist | AT2 | pulmonary alveolar type 2 cell | shared |
| celltypist | Activated CD4 T | CD4-positive, alpha-beta T cell | shared |
| celltypist | Alveolar fibroblasts | alveolar type 1 fibroblast cell | human_hlca_cl_label |
| celltypist | Alveolar fibroblasts | alveolar fibroblast | mouse_dictionary |
| celltypist | Alveolar macrophages | alveolar macrophage | shared |
| celltypist | B cells | B cell | shared |
| celltypist | B_memory | memory B cell | shared |
| celltypist | B_plasma_IgA | plasma cell | shared |
| celltypist | Basal cells | basal cell | shared |
| celltypist | Basophils | basophil | shared |
| celltypist | CD16+ NK cells | NK cell | shared |
| celltypist | CD4 T cells | CD4-positive, alpha-beta T cell | shared |
| celltypist | CD4-activated | — | shared |
| celltypist | CD4_EM/Effector | CD4-positive, alpha-beta T cell | shared |
| celltypist | CD8 T cells | CD8-positive, alpha-beta T cell | shared |
| celltypist | CD8 Tmem | effector memory CD8 T cell | shared |
| celltypist | Cholangiocytes | cholangiocyte | shared |
| celltypist | Classical monocytes | CD14-positive monocyte | human_dictionary |
| celltypist | Classical monocytes | classical monocyte | mouse_dictionary |
| celltypist | Cycling B cell | B cell | shared |
| celltypist | DC1 | cDC1 | shared |
| celltypist | DC2 | cDC2 | shared |
| celltypist | DC_plasmacytoid | plasmacytoid dendritic cell | shared |
| celltypist | Differentiated_KC | keratinocyte | shared |
| celltypist | EC aerocyte capillary | alveolar capillary type 2 endothelial cell | human_hlca_cl_label |
| celltypist | EC aerocyte capillary | aerocyte capillary endothelial cell | mouse_dictionary |
| celltypist | EC arterial | artery endothelial cell | shared |
| celltypist | EC general capillary | alveolar capillary type 1 endothelial cell | human_hlca_cl_label |
| celltypist | EC general capillary | general capillary endothelial cell | mouse_dictionary |
| celltypist | EC venous pulmonary | venous endothelial cell | shared |
| celltypist | EC venous systemic | venous endothelial cell | shared |
| celltypist | Eff-Tregs-IL32 | regulatory T cell | shared |
| celltypist | Endothelia_Lymphatic | lymphatic endothelial cell | shared |
| celltypist | Endothelia_vascular_Cap_a | alveolar capillary type 2 endothelial cell | shared |
| celltypist | Endothelia_vascular_Cap_g | alveolar capillary type 1 endothelial cell | shared |
| celltypist | Endothelial cells | endothelial cell | shared |
| celltypist | F2 | fibroblast | shared |
| celltypist | Fibro-prematrix | — | shared |
| celltypist | Fibro_adventitial | adventitial fibroblast | shared |
| celltypist | Fibro_alveolar | alveolar fibroblast | shared |
| celltypist | Fibro_myofibroblast | myofibroblast cell | shared |
| celltypist | Fibroblasts | fibroblast | shared |
| celltypist | HSC/MPP | hematopoietic stem and progenitor cell | shared |
| celltypist | Hepatocytes | hepatocyte | shared |
| celltypist | ILC3 | ILC3 | shared |
| celltypist | IgA plasma cell | plasma cell | shared |
| celltypist | IgG plasma cell | plasma cell | shared |
| celltypist | Kupffer cells | Kupffer cell | shared |
| celltypist | LE1 | lymphatic endothelial cell | shared |
| celltypist | LZ_DZ transition | germinal center B cell | shared |
| celltypist | LummHR-SCGB | — | shared |
| celltypist | MBC FCRL5+ | memory B cell | shared |
| celltypist | MMP Slan-like | macrophage | shared |
| celltypist | MMP9+ Inflammatory macrophage | macrophage | shared |
| celltypist | MRC | fibroblast | shared |
| celltypist | Macro-m2 | macrophage | shared |
| celltypist | Macro_2 | macrophage | shared |
| celltypist | Macro_alveolar | alveolar macrophage | shared |
| celltypist | Macro_intravascular | macrophage | shared |
| celltypist | Macrophages | macrophage | shared |
| celltypist | Mast | mast cell | shared |
| celltypist | Mast cells | mast cell | shared |
| celltypist | Mast_cell | mast cell | shared |
| celltypist | Mature IgA+ PC | plasma cell | shared |
| celltypist | Mature IgG+ PC | plasma cell | shared |
| celltypist | Mature venous EC | venous endothelial cell | shared |
| celltypist | Megakaryocytes/platelets | platelet | shared |
| celltypist | Melanocyte | melanocyte | shared |
| celltypist | Memory B cells | memory B cell | shared |
| celltypist | Mesothelium | mesothelial cell | shared |
| celltypist | Microfold cell | M cell of gut | shared |
| celltypist | Migratory DCs | mature regulatory dendritic cell | shared |
| celltypist | Mono+mono derived cells | monocyte | shared |
| celltypist | Monocyte-derived Mph | macrophage | shared |
| celltypist | Monocyte_CD14 | CD14-positive monocyte | shared |
| celltypist | Monocytes & Monocyte-derived cells | monocyte | shared |
| celltypist | Multiciliated (non-nasal) | ciliated cell | shared |
| celltypist | Muscle_pericyte_pulmonary | pericyte | shared |
| celltypist | NK cells | NK cell | shared |
| celltypist | NK_CD16hi | NK cell | shared |
| celltypist | Naive | naive B cell | shared |
| celltypist | Naive B | naive B cell | shared |
| celltypist | Naive B cells | naive B cell | shared |
| celltypist | Naive CD8 T | naive CD8 T cell | shared |
| celltypist | Neutrophils | neutrophil | shared |
| celltypist | Non-classical monocytes | CD16-positive monocyte | shared |
| celltypist | Paneth | Paneth cell | shared |
| celltypist | Peribronchial fibroblasts | fibroblast | shared |
| celltypist | Pericyte_2 | pericyte | shared |
| celltypist | Pericytes | pericyte | shared |
| celltypist | Plasma cells | plasma cell | shared |
| celltypist | Plasmacytoid DCs | plasmacytoid dendritic cell | shared |
| celltypist | Secretory_Club | club cell | shared |
| celltypist | Smooth muscle | smooth muscle cell | shared |
| celltypist | Stromal 1 (CCL11+) | fibroblast | shared |
| celltypist | Suprabasal | basal cell | shared |
| celltypist | T cells | T cell | shared |
| celltypist | T-Eff-Mem | effector memory CD8 T cell | shared |
| celltypist | TA | transit amplifying cell | shared |
| celltypist | Tc | CD8-positive, alpha-beta T cell | shared |
| celltypist | Tcm/Naive helper T cells | naive CD4 T cell | shared |
| celltypist | Tem/Effector helper T cells | memory CD4 T cell | shared |
| celltypist | Tem/Temra cytotoxic T cells | CD8 TEMRA cell | shared |
| celltypist | Tem/Trm cytotoxic T cells | effector memory CD8 T cell | shared |
| celltypist | Tfh | T follicular helper cell | shared |
| celltypist | VE3 | endothelial cell | shared |
| celltypist | VEGFA+ | macrophage | shared |
| celltypist | Vas-capillary | endothelial cell | shared |
| celltypist | ZNF683+ CD8 T | CD8-positive, alpha-beta T cell | shared |
| celltypist | csMBC | memory B cell | shared |
| celltypist | pDC | plasmacytoid dendritic cell | shared |
| celltypist | pDCs | plasmacytoid dendritic cell | shared |
| celltypist | pericytes | pericyte | shared |
| celltypist | pre-TB secretory | secretory cell | shared |
| gptcelltype_gpt52 | Adipocyte (intramuscular) | adipocyte | shared |
| gptcelltype_gpt52 | Aerocyte capillary endothelial cell | aerocyte capillary endothelial cell | shared |
| gptcelltype_gpt52 | Aerocyte capillary endothelial cell (Car4+) | aerocyte capillary endothelial cell | shared |
| gptcelltype_gpt52 | Airway epithelial cells (ciliated/secretory-like) | — | shared |
| gptcelltype_gpt52 | Airway smooth muscle cells | smooth muscle cell | shared |
| gptcelltype_gpt52 | Alveolar fibroblast (lipofibroblast) | alveolar fibroblast | shared |
| gptcelltype_gpt52 | Alveolar macrophage | alveolar macrophage | shared |
| gptcelltype_gpt52 | Alveolar macrophage (M2-like) | alveolar macrophage | shared |
| gptcelltype_gpt52 | Alveolar macrophages | alveolar macrophage | shared |
| gptcelltype_gpt52 | Alveolar macrophages (APOC1+/CCL18+) | alveolar macrophage | shared |
| gptcelltype_gpt52 | Alveolar type 1 (AT1) cell | pulmonary alveolar type 1 cell | shared |
| gptcelltype_gpt52 | Alveolar type 1 (AT1) cells | pulmonary alveolar type 1 cell | shared |
| gptcelltype_gpt52 | Alveolar type 2 (AT2) cell | pulmonary alveolar type 2 cell | shared |
| gptcelltype_gpt52 | Alveolar type 2 (AT2) cells | pulmonary alveolar type 2 cell | shared |
| gptcelltype_gpt52 | Alveolar type I / II epithelial cells (transitional) | — | shared |
| gptcelltype_gpt52 | Alveolar type I epithelial cells | pulmonary alveolar type 1 cell | shared |
| gptcelltype_gpt52 | Alveolar type II epithelial cell (AT2) | pulmonary alveolar type 2 cell | shared |
| gptcelltype_gpt52 | Alveolar type II epithelial cells | pulmonary alveolar type 2 cell | shared |
| gptcelltype_gpt52 | B cell | B cell | shared |
| gptcelltype_gpt52 | B cells | B cell | shared |
| gptcelltype_gpt52 | B cells (MS4A1/CD79A+) | B cell | shared |
| gptcelltype_gpt52 | B cells (antigen-presenting) | B cell | shared |
| gptcelltype_gpt52 | B cells (naive/memory) | B cell | shared |
| gptcelltype_gpt52 | Basal epithelial cells | basal cell | shared |
| gptcelltype_gpt52 | Basal keratinocytes | keratinocyte | shared |
| gptcelltype_gpt52 | Basophils | basophil | shared |
| gptcelltype_gpt52 | Blood endothelial cells | endothelial cell | shared |
| gptcelltype_gpt52 | CD4 memory T cells | memory CD4 T cell | shared |
| gptcelltype_gpt52 | CD4 memory T cells (IL7R+) | memory CD4 T cell | shared |
| gptcelltype_gpt52 | CD4+ T cell (memory/naive) | CD4-positive, alpha-beta T cell | shared |
| gptcelltype_gpt52 | CD4+ T cells | CD4-positive, alpha-beta T cell | shared |
| gptcelltype_gpt52 | CD8 effector memory T cells | effector memory CD8 T cell | shared |
| gptcelltype_gpt52 | Cancer-associated fibroblasts | fibroblast | shared |
| gptcelltype_gpt52 | Capillary endothelial cell | endothelial cell | shared |
| gptcelltype_gpt52 | Cholangiocytes | cholangiocyte | shared |
| gptcelltype_gpt52 | Cholangiocytes (bile duct epithelial cells) | cholangiocyte | shared |
| gptcelltype_gpt52 | Ciliated epithelial cell | ciliated cell | shared |
| gptcelltype_gpt52 | Ciliated epithelial cells | ciliated cell | shared |
| gptcelltype_gpt52 | Class-switched plasma cells (IgG+) | plasma cell | shared |
| gptcelltype_gpt52 | Classical monocytes (CD14+ FCN1+) | CD14-positive monocyte | shared |
| gptcelltype_gpt52 | Classical monocytes (CD14+ S100A8/A9 inflammatory) | CD14-positive monocyte | shared |
| gptcelltype_gpt52 | Classical monocytes (CD14+) | CD14-positive monocyte | shared |
| gptcelltype_gpt52 | Club (Clara) cell | club cell | shared |
| gptcelltype_gpt52 | Club/secretory epithelial cells (SCGB3A2+) | club cell | shared |
| gptcelltype_gpt52 | Collecting duct principal cells | renal principal cell | shared |
| gptcelltype_gpt52 | Conventional dendritic cells (HLA-II high; cDC) | cDC2 | shared |
| gptcelltype_gpt52 | Cycling/proliferating B cells (CDK6/SOX4) | B cell | shared |
| gptcelltype_gpt52 | Cycling/proliferating cells | — | shared |
| gptcelltype_gpt52 | Cycling/proliferating cells (G2/M) | — | shared |
| gptcelltype_gpt52 | Cytotoxic T / NK cells | — | shared |
| gptcelltype_gpt52 | Cytotoxic T cell / NK cell | — | shared |
| gptcelltype_gpt52 | Cytotoxic T cells | CD8-positive, alpha-beta T cell | shared |
| gptcelltype_gpt52 | Cytotoxic T cells / NK cells | — | shared |
| gptcelltype_gpt52 | Cytotoxic T/NK cells | — | shared |
| gptcelltype_gpt52 | Dendritic cell (antigen-presenting cell) | dendritic cell | shared |
| gptcelltype_gpt52 | Dendritic cells (conventional DCs) | cDC2 | shared |
| gptcelltype_gpt52 | Differentiated keratinocytes (suprabasal) | keratinocyte | shared |
| gptcelltype_gpt52 | Distal convoluted tubule (DCT) | kidney distal convoluted tubule epithelial cell | shared |
| gptcelltype_gpt52 | Doublet: club/AT2 with endothelial contamination | — | shared |
| gptcelltype_gpt52 | Endothelial cell | endothelial cell | shared |
| gptcelltype_gpt52 | Endothelial cells | endothelial cell | shared |
| gptcelltype_gpt52 | Endothelial cells (aerocyte) | aerocyte capillary endothelial cell | shared |
| gptcelltype_gpt52 | Endothelial cells (capillary) | general capillary endothelial cell | lung_tissue_panel |
| gptcelltype_gpt52 | Endothelial cells (capillary) | endothelial cell | non_lung_tissue |
| gptcelltype_gpt52 | Endothelial cells (vascular) | endothelial cell | shared |
| gptcelltype_gpt52 | Endothelial cells (venous/ACKR1+) | venous endothelial cell | shared |
| gptcelltype_gpt52 | Epithelial cells (goblet/enterocyte-like) | — | shared |
| gptcelltype_gpt52 | Erythrocytes | erythrocyte | shared |
| gptcelltype_gpt52 | Erythrocytes (red blood cells) | erythrocyte | shared |
| gptcelltype_gpt52 | FCGR3A+ non-classical monocytes | CD16-positive monocyte | shared |
| gptcelltype_gpt52 | Fast-twitch glycolytic skeletal muscle fiber | fast muscle fiber | shared |
| gptcelltype_gpt52 | Fast-twitch skeletal muscle fiber (type II) | fast muscle fiber | shared |
| gptcelltype_gpt52 | Fast-twitch skeletal muscle fiber (type IIx/IIb) | fast muscle fiber | shared |
| gptcelltype_gpt52 | Fibroblast (CAF) | fibroblast | shared |
| gptcelltype_gpt52 | Fibroblast (matrix fibroblast) | fibroblast | shared |
| gptcelltype_gpt52 | Fibroblast (perimysial/interstitial) | fibroblast | shared |
| gptcelltype_gpt52 | Fibroblast / stromal cell | fibroblast | shared |
| gptcelltype_gpt52 | Fibroblasts | fibroblast | shared |
| gptcelltype_gpt52 | Fibroblasts / pericytes (stromal) | — | shared |
| gptcelltype_gpt52 | General capillary endothelial cell | general capillary endothelial cell | shared |
| gptcelltype_gpt52 | Germinal center B cells | germinal center B cell | shared |
| gptcelltype_gpt52 | Hepatic stellate cells (activated) / vascular smooth muscle cells | — | shared |
| gptcelltype_gpt52 | Hepatocytes | hepatocyte | shared |
| gptcelltype_gpt52 | Hyperproliferative keratinocytes | keratinocyte | shared |
| gptcelltype_gpt52 | IL7R+ T cells (memory/activated, likely CD4) | CD4-positive, alpha-beta T cell | shared |
| gptcelltype_gpt52 | Inflammatory fibroblasts | fibroblast | shared |
| gptcelltype_gpt52 | Inflammatory fibroblasts / stromal cells | — | shared |
| gptcelltype_gpt52 | Inflammatory keratinocytes | keratinocyte | shared |
| gptcelltype_gpt52 | Inflammatory monocytes | CD14-positive monocyte | shared |
| gptcelltype_gpt52 | Inflammatory monocytes (activated) | CD14-positive monocyte | shared |
| gptcelltype_gpt52 | Inflammatory myeloid cells (CXCL8+ neutrophil/monocyte-like) | myeloid cell | shared |
| gptcelltype_gpt52 | Intestinal epithelial cells (enterocyte/crypt progenitor) | — | shared |
| gptcelltype_gpt52 | Kupffer cells (liver macrophages) | Kupffer cell | shared |
| gptcelltype_gpt52 | Kupffer cells / macrophages | — | shared |
| gptcelltype_gpt52 | Liver sinusoidal endothelial cells | liver sinusoidal endothelial cell | shared |
| gptcelltype_gpt52 | Low-quality/dying cells (high mitochondrial RNA) | — | shared |
| gptcelltype_gpt52 | Low-quality/dying cells (high mitochondrial) | — | shared |
| gptcelltype_gpt52 | Luminal epithelial tumor cells | epithelial cell | shared |
| gptcelltype_gpt52 | Lymphatic endothelial cell | lymphatic endothelial cell | shared |
| gptcelltype_gpt52 | Lymphatic endothelial cells | lymphatic endothelial cell | shared |
| gptcelltype_gpt52 | Macrophage (C1QC+) | macrophage | shared |
| gptcelltype_gpt52 | Macrophage (M2-like) | macrophage | shared |
| gptcelltype_gpt52 | Macrophage / monocyte | macrophage | shared |
| gptcelltype_gpt52 | Macrophages | macrophage | shared |
| gptcelltype_gpt52 | Macrophages (CD163+ / S100A9+) | macrophage | shared |
| gptcelltype_gpt52 | Macrophages (CD163+) | macrophage | shared |
| gptcelltype_gpt52 | Malignant epithelial cell (tumor) | epithelial cell | shared |
| gptcelltype_gpt52 | Malignant epithelial cells (EPCAM+ tumor) | epithelial cell | shared |
| gptcelltype_gpt52 | Malignant epithelial cells (basal-like squamous) | epithelial cell | shared |
| gptcelltype_gpt52 | Malignant epithelial cells (basal/squamous) | epithelial cell | shared |
| gptcelltype_gpt52 | Malignant epithelial cells (keratinized/inflammatory squamous) | epithelial cell | shared |
| gptcelltype_gpt52 | Malignant epithelial cells (squamous carcinoma) | epithelial cell | shared |
| gptcelltype_gpt52 | Mast cell | mast cell | shared |
| gptcelltype_gpt52 | Mast cells | mast cell | shared |
| gptcelltype_gpt52 | Mature dendritic cell (LAMP3+) | mature regulatory dendritic cell | shared |
| gptcelltype_gpt52 | Mesothelial cell | mesothelial cell | shared |
| gptcelltype_gpt52 | Monocyte / macrophage | — | shared |
| gptcelltype_gpt52 | Monocytes (inflammatory) | monocyte | shared |
| gptcelltype_gpt52 | Monocytes / macrophages | — | shared |
| gptcelltype_gpt52 | Monocytes / macrophages (inflammatory) | — | shared |
| gptcelltype_gpt52 | Monocytes / macrophages (interstitial) | — | shared |
| gptcelltype_gpt52 | Monocytes/Macrophages | macrophage | permissive_single_species |
| gptcelltype_gpt52 | Monocytes/Macrophages | — | strict_unmapped_composite |
| gptcelltype_gpt52 | Monocytes/Macrophages (antigen-presenting) | — | shared |
| gptcelltype_gpt52 | Muscle satellite cell | skeletal muscle satellite cell | shared |
| gptcelltype_gpt52 | Myeloid antigen-presenting cells (macrophage/monocyte/DC) | myeloid cell | shared |
| gptcelltype_gpt52 | Myeloid cells (monocytes/macrophages) | myeloid cell | shared |
| gptcelltype_gpt52 | NK cells | NK cell | shared |
| gptcelltype_gpt52 | NK cells (FGFBP2+ cytotoxic) | NK cell | shared |
| gptcelltype_gpt52 | NK cells (cytotoxic) | NK cell | shared |
| gptcelltype_gpt52 | NK cells / cytotoxic T cells | — | shared |
| gptcelltype_gpt52 | Naive/central memory CD4 T cells | CD4-positive, alpha-beta T cell | shared |
| gptcelltype_gpt52 | Natural killer cells | NK cell | shared |
| gptcelltype_gpt52 | Neuronal cells | neuron | shared |
| gptcelltype_gpt52 | Neutrophil | neutrophil | shared |
| gptcelltype_gpt52 | Neutrophils | neutrophil | shared |
| gptcelltype_gpt52 | Non-classical monocytes (FCGR3A+ CD16+) | CD16-positive monocyte | shared |
| gptcelltype_gpt52 | Oxidative skeletal muscle fiber (type I/IIa) | slow muscle fiber | shared |
| gptcelltype_gpt52 | Paneth cells | Paneth cell | shared |
| gptcelltype_gpt52 | Pericyte | pericyte | shared |
| gptcelltype_gpt52 | Pericyte / vascular smooth muscle–like cell | — | shared |
| gptcelltype_gpt52 | Pericytes / vascular smooth muscle cells | — | shared |
| gptcelltype_gpt52 | Plasma cell | plasma cell | shared |
| gptcelltype_gpt52 | Plasma cells | plasma cell | shared |
| gptcelltype_gpt52 | Plasma cells (IgA) | plasma cell | shared |
| gptcelltype_gpt52 | Plasma cells (IgG) | plasma cell | shared |
| gptcelltype_gpt52 | Plasma cells (IgM+) | plasma cell | shared |
| gptcelltype_gpt52 | Plasmacytoid dendritic cell (pDC) | plasmacytoid dendritic cell | shared |
| gptcelltype_gpt52 | Plasmacytoid dendritic cells | plasmacytoid dendritic cell | shared |
| gptcelltype_gpt52 | Plasmacytoid dendritic cells (pDC) | plasmacytoid dendritic cell | shared |
| gptcelltype_gpt52 | Plasmacytoid dendritic cells (pDCs) | plasmacytoid dendritic cell | shared |
| gptcelltype_gpt52 | Platelets / megakaryocytes | platelet | shared |
| gptcelltype_gpt52 | Platelets/megakaryocytes | platelet | shared |
| gptcelltype_gpt52 | Proximal tubule (S1/S2) | kidney proximal convoluted tubule epithelial cell | shared |
| gptcelltype_gpt52 | Proximal tubule (S3/organic anion–secreting) | kidney proximal straight tubule epithelial cell | shared |
| gptcelltype_gpt52 | Ribosomal/high-translation cells | — | shared |
| gptcelltype_gpt52 | Ribosomal/low-quality cells (unassigned) | — | shared |
| gptcelltype_gpt52 | Schwann cell / peripheral glia | Schwann cell | shared |
| gptcelltype_gpt52 | Schwann cells | Schwann cell | shared |
| gptcelltype_gpt52 | Secretory epithelial cells (SCGB3A2+ club-like) | club cell | shared |
| gptcelltype_gpt52 | Secretory epithelial cells (WFDC2+/SLPI+; glandular/serous-like) | club cell | shared |
| gptcelltype_gpt52 | Secretory epithelial cells (glandular-like) | epithelial cell | shared |
| gptcelltype_gpt52 | Skeletal muscle fiber (mitochondria-rich/oxidative) | skeletal muscle fiber | shared |
| gptcelltype_gpt52 | Smooth muscle cell | smooth muscle cell | shared |
| gptcelltype_gpt52 | Stressed/activated epithelial tumor cells | epithelial cell | shared |
| gptcelltype_gpt52 | Stressed/inflammatory malignant epithelial cells | epithelial cell | shared |
| gptcelltype_gpt52 | T cell | T cell | shared |
| gptcelltype_gpt52 | T cells | T cell | shared |
| gptcelltype_gpt52 | T cells (CD8/NK-like) | T cell | shared |
| gptcelltype_gpt52 | T cells / NK cells | — | shared |
| gptcelltype_gpt52 | T regulatory cell (Treg) | regulatory T cell | shared |
| gptcelltype_gpt52 | Thick ascending limb (TAL) | kidney loop of Henle thick ascending limb epithelial cell | shared |
| gptcelltype_gpt52 | Vascular endothelial cells | endothelial cell | shared |
| gptcelltype_gpt52 | Vascular smooth muscle cell | smooth muscle cell | shared |
| gptcelltype_gpt52 | Vascular smooth muscle cell / pericyte | smooth muscle cell | shared |
| gptcelltype_gpt52 | Vascular smooth muscle cells | smooth muscle cell | shared |
| sctype | Airway goblet cells | lung goblet cell | shared |
| sctype | Alveolar macrophages | alveolar macrophage | shared |
| sctype | Basal cells (Airway progenitor cells) | basal cell | shared |
| sctype | Basophils | basophil | shared |
| sctype | CD8+ NKT-like cells | mature NK T cell | shared |
| sctype | Cancer cells | epithelial cell | shared |
| sctype | Cancer stem cells | epithelial cell | shared |
| sctype | Cholangiocytes | cholangiocyte | shared |
| sctype | Ciliated cells | ciliated cell | shared |
| sctype | Clara cells | club cell | shared |
| sctype | Classical Monocytes | CD14-positive monocyte | shared |
| sctype | Distal tubule cells | kidney distal convoluted tubule epithelial cell | shared |
| sctype | ENS glia | glial cell | shared |
| sctype | ENS neurons | neuron | shared |
| sctype | Effector CD4+ T cells | CD4-positive, alpha-beta T cell | shared |
| sctype | Effector CD8+ T cells | effector memory CD8 T cell | shared |
| sctype | Endothelial | endothelial cell | shared |
| sctype | Endothelial cell | endothelial cell | shared |
| sctype | Endothelial cells | endothelial cell | shared |
| sctype | Fibroblasts | fibroblast | shared |
| sctype | HSC/MPP cells | — | shared |
| sctype | Hematopoietic cell | leukocyte | shared |
| sctype | Hematopoietic cells | leukocyte | shared |
| sctype | Hepatic stellate cells | hepatic stellate cell | shared |
| sctype | Hepatocytes | hepatocyte | shared |
| sctype | Immune system cells | leukocyte | shared |
| sctype | Intermediate monocytes | monocyte | shared |
| sctype | Intestinal epithelial cells | epithelial cell | shared |
| sctype | Kupffer cells | Kupffer cell | shared |
| sctype | Loop of Henle cells | kidney loop of Henle epithelial cell | shared |
| sctype | Lymphatic endothelial cells | lymphatic endothelial cell | shared |
| sctype | Lymphoid cells | lymphocyte | shared |
| sctype | Macrophages | macrophage | shared |
| sctype | Mast cells | mast cell | shared |
| sctype | Megakaryocytes | megakaryocyte | shared |
| sctype | Memory CD4+ T cells | memory CD4 T cell | shared |
| sctype | Mesothelial cells | mesothelial cell | shared |
| sctype | Monocytes | monocyte | shared |
| sctype | Myeloid Dendritic cells | cDC2 | shared |
| sctype | Myeloid cells | myeloid cell | shared |
| sctype | Naive B cells | naive B cell | shared |
| sctype | Naive CD4+ T cells | naive CD4 T cell | shared |
| sctype | Naive CD8+ T cells | naive CD8 T cell | shared |
| sctype | Natural killer cells | NK cell | shared |
| sctype | Neutrophils | neutrophil | shared |
| sctype | Non-classical monocytes | CD16-positive monocyte | shared |
| sctype | Plasma B cells | plasma cell | shared |
| sctype | Plasmacytoid Dendritic cells | plasmacytoid dendritic cell | shared |
| sctype | Platelets | platelet | shared |
| sctype | Pre-B cells | B cell | shared |
| sctype | Principal cells (Collecting duct system) | renal principal cell | shared |
| sctype | Progenitor cells | — | shared |
| sctype | Proximal tubule cells | epithelial cell of proximal tubule | shared |
| sctype | Pulmonary alveolar type I cells | pulmonary alveolar type 1 cell | shared |
| sctype | Pulmonary alveolar type II cells | pulmonary alveolar type 2 cell | shared |
| sctype | Satellite cells | skeletal muscle satellite cell | shared |
| sctype | Schwann cells | Schwann cell | shared |
| sctype | Skeletal muscle cells | skeletal muscle fiber | shared |
| sctype | Smooth muscle cells | smooth muscle cell | shared |
| sctype | Stromal cells | stromal cell | shared |
| sctype | Stromal cells | stromal cell | shared |
| sctype | Vascular endothelial cells | endothelial cell | shared |
| sctype | α-intercalated cells (Collecting duct system) | renal alpha-intercalated cell | shared |

Notes: Total 355 entries (gptcelltype_gpt52: 176; celltypist: 116; sctype: 63). GPTCelltype itself returned only the raw labels; canonical labels and subsequent CL comparisons were obtained through our post hoc mapping. An em-dash (—) in the canonical dictionary label column denotes raw strings intentionally left unmapped under strict single-label scoring (n = 35).

**Supplementary Table S2. Per-cluster ground truth, purity, and full Cell Ontology DAG prediction categories across all 235 judged clusters from the 16 benchmark datasets (source: supplementary_cluster_predictions_all16.tsv).**

| **Dataset** | **Cohort** | **Sp.** | **Cl.** | **Purity** | **Reference label** | **ATA + gpt-5.2** | **marker + gpt-5.2** | **GPTCelltype** | **CellTypist** | **ATA + parent** | **ATA local** | **marker_only** | **ScType** |
| --- | --- | --- | --- | --- | --- | --- | --- | --- | --- | --- | --- | --- | --- |
| hao2021_pbmc__P1 | healthy_human | H | 0 | 0.768 | memory CD4 T cell | coarser | coarser | coarser | wrong | coarser | coarser | coarser | wrong |
| hao2021_pbmc__P1 | healthy_human | H | 1 | 0.582 | naive CD4 T cell | coarser | exact | abst | exact | coarser | coarser | abst | wrong |
| hao2021_pbmc__P1 | healthy_human | H | 2 | 0.991 | CD14-positive monocyte | exact | exact | exact | exact | exact | exact | exact | exact |
| hao2021_pbmc__P1 | healthy_human | H | 3 | 0.893 | CD16-positive monocyte | wrong | exact | exact | exact | wrong | wrong | exact | exact |
| hao2021_pbmc__P1 | healthy_human | H | 4 | 0.982 | CD14-positive monocyte | exact | exact | exact | exact | exact | exact | exact | exact |
| hao2021_pbmc__P1 | healthy_human | H | 5 | 0.923 | NK cell | exact | exact | exact | exact | exact | exact | exact | exact |
| hao2021_pbmc__P1 | healthy_human | H | 6 | 0.421 | effector memory CD8 T cell | exact | exact | wrong | exact | exact | exact | exact | exact |
| hao2021_pbmc__P1 | healthy_human | H | 7 | 0.681 | naive B cell | coarser | coarser | coarser | exact | coarser | coarser | coarser | coarser |
| hao2021_pbmc__P1 | healthy_human | H | 8 | 0.984 | plasmacytoid dendritic cell | exact | exact | exact | exact | exact | exact | exact | exact |
| hao2021_pbmc__P1 | healthy_human | H | 9 | 0.883 | cDC2 | exact | exact | exact | exact | exact | exact | exact | exact |
| hao2021_pbmc__P1 | healthy_human | H | 10 | 0.617 | effector memory CD8 T cell | coarser | wrong | wrong | wrong | coarser | coarser | abst | exact |
| hao2021_pbmc__P1 | healthy_human | H | 11 | 0.995 | hematopoietic stem and progenitor cell | exact | exact | wrong | exact | exact | exact | exact | wrong |
| hao2021_pbmc__P1 | healthy_human | H | 12 | 1.000 | platelet | exact | exact | exact | exact | exact | exact | exact | exact |
| hao2021_pbmc__P8 | healthy_human | H | 0 | 0.992 | CD14-positive monocyte | exact | exact | exact | exact | exact | exact | exact | exact |
| hao2021_pbmc__P8 | healthy_human | H | 1 | 0.728 | effector memory CD8 T cell | wrong | wrong | abst | wrong | wrong | wrong | abst | exact |
| hao2021_pbmc__P8 | healthy_human | H | 2 | 0.850 | effector memory CD8 T cell | exact | exact | exact | exact | exact | exact | exact | exact |
| hao2021_pbmc__P8 | healthy_human | H | 3 | 0.724 | memory CD4 T cell | coarser | coarser | exact | exact | coarser | coarser | coarser | coarser |
| hao2021_pbmc__P8 | healthy_human | H | 4 | 0.621 | naive CD4 T cell | exact | coarser | abst | exact | exact | exact | coarser | exact |
| hao2021_pbmc__P8 | healthy_human | H | 5 | 0.970 | CD14-positive monocyte | exact | exact | exact | exact | exact | exact | exact | exact |
| hao2021_pbmc__P8 | healthy_human | H | 6 | 0.986 | CD16-positive monocyte | exact | exact | exact | exact | exact | exact | exact | exact |
| hao2021_pbmc__P8 | healthy_human | H | 7 | 0.894 | NK cell | finer | exact | exact | exact | finer | finer | abst | exact |
| hao2021_pbmc__P8 | healthy_human | H | 8 | 0.429 | memory B cell | coarser | coarser | coarser | exact | coarser | coarser | abst | wrong |
| hao2021_pbmc__P8 | healthy_human | H | 9 | 0.922 | cDC2 | exact | exact | exact | exact | exact | exact | exact | exact |
| hao2021_pbmc__P8 | healthy_human | H | 10 | 0.827 | plasmacytoid dendritic cell | exact | exact | exact | exact | exact | exact | exact | exact |
| hao2021_pbmc__P8 | healthy_human | H | 11 | 1.000 | platelet | exact | exact | exact | exact | exact | exact | abst | exact |
| tabula_sapiens_lung__TSP2 | healthy_human | H | 0 | 0.583 | monocyte | finer | finer | exact | finer | abst | abst | finer | coarser |
| tabula_sapiens_lung__TSP2 | healthy_human | H | 1 | 0.639 | macrophage | finer | finer | exact | exact | abst | abst | finer | finer |
| tabula_sapiens_lung__TSP2 | healthy_human | H | 2 | 0.468 | monocyte | abst | finer | wrong | finer | abst | abst | abst | wrong |
| tabula_sapiens_lung__TSP2 | healthy_human | H | 3 | 0.989 | macrophage | finer | finer | finer | finer | finer | finer | abst | finer |
| tabula_sapiens_lung__TSP2 | healthy_human | H | 4 | 0.999 | pulmonary alveolar type 2 cell | exact | exact | exact | exact | exact | exact | exact | exact |
| tabula_sapiens_lung__TSP2 | healthy_human | H | 5 | 0.668 | venous endothelial cell | exact | exact | exact | exact | exact | exact | exact | coarser |
| tabula_sapiens_lung__TSP2 | healthy_human | H | 6 | 0.514 | pericyte | exact | exact | abst | exact | abst | abst | abst | wrong |
| tabula_sapiens_lung__TSP2 | healthy_human | H | 7 | 0.983 | pulmonary alveolar type 2 cell | exact | exact | exact | exact | exact | exact | exact | exact |
| tabula_sapiens_lung__TSP2 | healthy_human | H | 8 | 0.820 | club cell | wrong | exact | exact | abst | wrong | wrong | exact | wrong |
| tabula_sapiens_lung__TSP2 | healthy_human | H | 9 | 0.971 | basal cell | exact | exact | exact | exact | exact | exact | exact | exact |
| tabula_sapiens_lung__TSP2 | healthy_human | H | 10 | 0.997 | endothelial cell | finer | finer | finer | finer | finer | finer | finer | exact |
| tabula_sapiens_lung__TSP2 | healthy_human | H | 11 | 0.943 | endothelial cell | exact | exact | finer | finer | exact | exact | exact | exact |
| tabula_sapiens_lung__TSP2 | healthy_human | H | 12 | 0.524 | CD8-positive, alpha-beta T cell | coarser | coarser | coarser | wrong | coarser | coarser | abst | coarser |
| tabula_sapiens_lung__TSP2 | healthy_human | H | 13 | 0.965 | B cell | exact | exact | exact | exact | exact | exact | exact | coarser |
| tabula_sapiens_lung__TSP2 | healthy_human | H | 14 | 0.701 | lung goblet cell | wrong | wrong | wrong | wrong | wrong | wrong | wrong | exact |
| tabula_sapiens_lung__TSP2 | healthy_human | H | 15 | 0.905 | basophil | wrong | wrong | wrong | wrong | wrong | wrong | wrong | wrong |
| tabula_sapiens_lung__TSP2 | healthy_human | H | 16 | 0.925 | NK cell | exact | exact | abst | exact | exact | exact | exact | abst |
| tabula_sapiens_lung__TSP2 | healthy_human | H | 17 | 0.924 | ciliated cell | exact | exact | exact | exact | exact | exact | abst | exact |
| tabula_sapiens_lung__TSP2 | healthy_human | H | 18 | 0.881 | macrophage | abst | finer | finer | wrong | abst | abst | abst | wrong |
| tabula_sapiens_lung__TSP14 | healthy_human | H | 0 | 0.467 | macrophage | finer | finer | exact | exact | abst | abst | abst | finer |
| tabula_sapiens_lung__TSP14 | healthy_human | H | 1 | 0.699 | endothelial cell | finer | exact | exact | finer | finer | finer | exact | exact |
| tabula_sapiens_lung__TSP14 | healthy_human | H | 2 | 0.664 | adventitial fibroblast | wrong | coarser | coarser | wrong | coarser | abst | coarser | coarser |
| tabula_sapiens_lung__TSP14 | healthy_human | H | 3 | 0.658 | CD4-positive, alpha-beta T cell | exact | exact | coarser | exact | exact | exact | exact | coarser |
| tabula_sapiens_lung__TSP14 | healthy_human | H | 4 | 0.969 | pulmonary alveolar type 2 cell | exact | exact | exact | exact | exact | exact | exact | exact |
| tabula_sapiens_lung__TSP14 | healthy_human | H | 5 | 0.851 | endothelial cell | finer | finer | finer | finer | finer | finer | finer | exact |
| tabula_sapiens_lung__TSP14 | healthy_human | H | 6 | 0.524 | arterial endothelial cell | wrong | wrong | coarser | wrong | wrong | wrong | wrong | coarser |
| tabula_sapiens_lung__TSP14 | healthy_human | H | 7 | 0.395 | basal cell | abst | abst | exact | wrong | abst | abst | abst | wrong |
| tabula_sapiens_lung__TSP14 | healthy_human | H | 8 | 0.971 | pulmonary alveolar type 1 cell | exact | exact | exact | exact | exact | exact | exact | exact |
| tabula_sapiens_lung__TSP14 | healthy_human | H | 9 | 0.962 | pulmonary alveolar type 1 cell | exact | exact | abst | exact | exact | exact | exact | exact |
| tabula_sapiens_lung__TSP14 | healthy_human | H | 10 | 0.985 | neutrophil | exact | exact | exact | wrong | exact | exact | exact | wrong |
| tabula_sapiens_lung__TSP14 | healthy_human | H | 11 | 0.968 | pulmonary alveolar type 1 cell | exact | exact | abst | exact | abst | abst | exact | exact |
| tabula_sapiens_lung__TSP14 | healthy_human | H | 12 | 0.857 | pulmonary alveolar type 2 cell | abst | wrong | abst | exact | abst | abst | abst | wrong |
| tabula_sapiens_liver__TSP19 | healthy_human | H | 0 | 0.695 | monocyte | finer | finer | finer | exact | finer | finer | finer | wrong |
| tabula_sapiens_liver__TSP19 | healthy_human | H | 1 | 0.946 | macrophage | finer | finer | abst | exact | abst | abst | abst | finer |
| tabula_sapiens_liver__TSP19 | healthy_human | H | 2 | 0.986 | hepatocyte | exact | exact | exact | exact | exact | exact | exact | exact |
| tabula_sapiens_liver__TSP19 | healthy_human | H | 3 | 0.993 | hepatic stellate cell | wrong | wrong | abst | coarser | abst | abst | wrong | exact |
| tabula_sapiens_liver__TSP19 | healthy_human | H | 4 | 0.535 | CD8-positive, alpha-beta T cell | abst | abst | abst | coarser | abst | abst | abst | coarser |
| tabula_sapiens_liver__TSP19 | healthy_human | H | 5 | 0.909 | endothelial cell | exact | wrong | finer | exact | exact | exact | wrong | exact |
| tabula_sapiens_liver__TSP19 | healthy_human | H | 6 | 0.971 | endothelial cell | wrong | wrong | finer | exact | wrong | wrong | wrong | exact |
| tabula_sapiens_liver__TSP19 | healthy_human | H | 7 | 0.996 | macrophage | finer | finer | abst | exact | finer | finer | finer | finer |
| tabula_sapiens_liver__TSP19 | healthy_human | H | 8 | 0.932 | B cell | exact | exact | exact | exact | exact | exact | abst | coarser |
| tabula_sapiens_liver__TSP19 | healthy_human | H | 9 | 0.979 | hepatocyte | exact | exact | exact | exact | exact | exact | exact | exact |
| tabula_sapiens_liver__TSP19 | healthy_human | H | 10 | 0.998 | cholangiocyte | exact | exact | exact | exact | exact | exact | abst | exact |
| tabula_sapiens_liver__TSP19 | healthy_human | H | 11 | 0.954 | plasma cell | exact | exact | exact | exact | exact | exact | exact | coarser |
| tabula_sapiens_liver__TSP19 | healthy_human | H | 12 | 0.903 | erythrocyte | wrong | exact | exact | wrong | exact | abst | exact | abst |
| tabula_sapiens_liver__TSP14 | healthy_human | H | 0 | 0.696 | hepatocyte | wrong | wrong | wrong | exact | wrong | wrong | wrong | wrong |
| tabula_sapiens_liver__TSP14 | healthy_human | H | 1 | 0.570 | CD8-positive, alpha-beta T cell | abst | abst | coarser | wrong | abst | abst | abst | coarser |
| tabula_sapiens_liver__TSP14 | healthy_human | H | 2 | 0.961 | cholangiocyte | exact | exact | exact | exact | exact | exact | exact | exact |
| tabula_sapiens_liver__TSP14 | healthy_human | H | 3 | 0.908 | endothelial cell | exact | wrong | finer | exact | exact | exact | wrong | exact |
| tabula_sapiens_liver__TSP14 | healthy_human | H | 4 | 1.000 | hepatocyte | abst | exact | exact | exact | abst | abst | exact | exact |
| tabula_sapiens_liver__TSP14 | healthy_human | H | 5 | 1.000 | hepatocyte | exact | exact | exact | exact | exact | exact | exact | exact |
| tabula_sapiens_liver__TSP14 | healthy_human | H | 6 | 1.000 | hepatocyte | exact | exact | exact | exact | abst | abst | exact | exact |
| tabula_sapiens_liver__TSP14 | healthy_human | H | 7 | 1.000 | hepatocyte | exact | exact | exact | exact | exact | exact | exact | exact |
| tabula_sapiens_liver__TSP14 | healthy_human | H | 8 | 1.000 | hepatocyte | abst | exact | abst | exact | abst | abst | exact | abst |
| tabula_sapiens_liver__TSP14 | healthy_human | H | 9 | 1.000 | hepatocyte | exact | exact | exact | exact | abst | abst | exact | exact |
| tabula_sapiens_liver__TSP14 | healthy_human | H | 10 | 0.550 | macrophage | finer | finer | finer | exact | abst | abst | abst | finer |
| tabula_sapiens_liver__TSP14 | healthy_human | H | 11 | 1.000 | neutrophil | exact | exact | abst | wrong | exact | exact | exact | wrong |
| tabula_sapiens_liver__TSP14 | healthy_human | H | 12 | 0.988 | erythrocyte | exact | exact | exact | wrong | exact | exact | exact | abst |
| mouse_lung_postflu__normal | mouse | M | 4 | 1.000 | adventitial fibroblast | wrong | wrong | abst | wrong | wrong | wrong | wrong | abst |
| mouse_lung_postflu__normal | mouse | M | 5 | 0.536 | smooth muscle cell | exact | exact | exact | exact | exact | exact | exact | wrong |
| mouse_lung_postflu__normal | mouse | M | 6 | 0.832 | B cell | exact | exact | exact | exact | exact | exact | exact | coarser |
| mouse_lung_postflu__normal | mouse | M | 7 | 0.870 | T cell | finer | finer | exact | finer | finer | finer | finer | coarser |
| mouse_lung_postflu__normal | mouse | M | 8 | 1.000 | ciliated cell | wrong | wrong | exact | exact | wrong | wrong | wrong | exact |
| mouse_lung_postflu__normal | mouse | M | 9 | 0.987 | adventitial fibroblast | coarser | coarser | coarser | wrong | coarser | coarser | coarser | coarser |
| mouse_lung_postflu__normal | mouse | M | 10 | 0.634 | classical monocyte | exact | coarser | abst | exact | exact | exact | coarser | wrong |
| mouse_lung_postflu__normal | mouse | M | 11 | 0.869 | cDC2 | exact | wrong | coarser | wrong | abst | abst | wrong | coarser |
| mouse_lung_postflu__normal | mouse | M | 13 | 0.601 | venous endothelial cell | exact | wrong | wrong | wrong | coarser | abst | abst | coarser |
| mouse_lung_postflu__normal | mouse | M | 14 | 0.983 | pulmonary alveolar type 2 cell | exact | exact | exact | exact | abst | abst | abst | exact |
| mouse_lung_postflu__normal | mouse | M | 16 | 0.997 | pulmonary alveolar type 1 cell | exact | exact | exact | exact | exact | exact | exact | exact |
| mouse_lung_postflu__normal | mouse | M | 17 | 0.989 | alveolar macrophage | exact | exact | exact | coarser | exact | exact | exact | exact |
| mouse_lung_postflu__normal | mouse | M | 19 | 1.000 | mesothelial cell | exact | exact | exact | exact | exact | exact | exact | exact |
| mouse_lung_postflu__normal | mouse | M | 20 | 1.000 | neutrophil | exact | exact | exact | wrong | exact | exact | exact | wrong |
| mouse_liver_e9de826e__normal | mouse | M | 0 | 1.000 | B cell | exact | exact | exact | exact | exact | exact | exact | abst |
| mouse_liver_e9de826e__normal | mouse | M | 1 | 1.000 | B cell | exact | exact | exact | exact | exact | exact | exact | coarser |
| mouse_liver_e9de826e__normal | mouse | M | 3 | 0.781 | CD8-positive, alpha-beta T cell | coarser | coarser | coarser | coarser | coarser | coarser | coarser | coarser |
| mouse_liver_e9de826e__normal | mouse | M | 4 | 0.803 | CD8-positive, alpha-beta T cell | finer | finer | coarser | coarser | finer | finer | finer | coarser |
| mouse_liver_e9de826e__normal | mouse | M | 5 | 0.992 | NK cell | exact | exact | exact | exact | exact | exact | abst | coarser |
| mouse_liver_e9de826e__normal | mouse | M | 8 | 1.000 | hepatocyte | exact | exact | exact | exact | exact | exact | exact | exact |
| mouse_liver_e9de826e__normal | mouse | M | 9 | 1.000 | endothelial cell | finer | wrong | finer | exact | finer | finer | wrong | exact |
| mouse_liver_e9de826e__normal | mouse | M | 10 | 0.999 | endothelial cell | finer | wrong | finer | exact | finer | finer | wrong | exact |
| mouse_liver_e9de826e__normal | mouse | M | 11 | 1.000 | endothelial cell | finer | finer | exact | exact | finer | finer | finer | exact |
| mouse_liver_e9de826e__normal | mouse | M | 13 | 0.812 | Kupffer cell | exact | exact | exact | exact | exact | exact | abst | exact |
| mouse_liver_e9de826e__normal | mouse | M | 14 | 1.000 | cholangiocyte | exact | exact | exact | exact | abst | abst | abst | exact |
| mouse_muscle_2ab892f9__15k | mouse | M | 0 | 1.000 | fast muscle fiber | exact | exact | exact | — | abst | abst | exact | abst |
| mouse_muscle_2ab892f9__15k | mouse | M | 1 | 0.997 | fast muscle fiber | wrong | wrong | exact | — | abst | abst | abst | abst |
| mouse_muscle_2ab892f9__15k | mouse | M | 2 | 0.999 | fast muscle fiber | exact | exact | exact | — | exact | exact | abst | abst |
| mouse_muscle_2ab892f9__15k | mouse | M | 3 | 0.995 | fast muscle fiber | abst | wrong | exact | — | abst | abst | wrong | coarser |
| mouse_muscle_2ab892f9__15k | mouse | M | 5 | 0.533 | pericyte | exact | exact | wrong | — | exact | exact | exact | wrong |
| mouse_muscle_2ab892f9__15k | mouse | M | 6 | 0.987 | fibroblast | exact | exact | exact | — | exact | exact | exact | abst |
| mouse_muscle_2ab892f9__15k | mouse | M | 7 | 0.977 | fibroblast | abst | wrong | wrong | — | abst | abst | wrong | wrong |
| mouse_muscle_2ab892f9__15k | mouse | M | 8 | 0.979 | fibroblast | exact | exact | exact | — | exact | exact | exact | wrong |
| mouse_muscle_2ab892f9__15k | mouse | M | 9 | 0.991 | macrophage | finer | finer | exact | — | abst | abst | finer | coarser |
| mouse_muscle_2ab892f9__15k | mouse | M | 10 | 0.976 | macrophage | finer | finer | exact | — | abst | abst | finer | coarser |
| mouse_muscle_2ab892f9__15k | mouse | M | 11 | 0.981 | endothelial cell | exact | exact | exact | — | exact | exact | exact | exact |
| mouse_muscle_2ab892f9__15k | mouse | M | 12 | 0.985 | skeletal muscle satellite cell | exact | exact | exact | — | exact | exact | exact | exact |
| mouse_muscle_2ab892f9__15k | mouse | M | 14 | 1.000 | fast muscle fiber | exact | exact | wrong | — | abst | abst | exact | coarser |
| tme_luad_01ff5cf0__KNUH22 | tme | H | 0 | 0.954 | regulatory T cell | exact | exact | exact | coarser | exact | exact | exact | coarser |
| tme_luad_01ff5cf0__KNUH22 | tme | H | 1 | 0.774 | CD8-positive, alpha-beta T cell | finer | finer | abst | exact | finer | finer | finer | abst |
| tme_luad_01ff5cf0__KNUH22 | tme | H | 2 | 1.000 | epithelial cell | finer | finer | finer | finer | finer | finer | finer | finer |
| tme_luad_01ff5cf0__KNUH22 | tme | H | 3 | 0.977 | epithelial cell | finer | finer | exact | finer | finer | abst | finer | finer |
| tme_luad_01ff5cf0__KNUH22 | tme | H | 4 | 0.978 | fibroblast | wrong | wrong | wrong | wrong | abst | abst | abst | exact |
| tme_luad_01ff5cf0__KNUH22 | tme | H | 5 | 0.690 | cDC2 | abst | abst | abst | exact | abst | abst | abst | wrong |
| tme_luad_01ff5cf0__KNUH22 | tme | H | 6 | 1.000 | plasmacytoid dendritic cell | exact | exact | exact | exact | exact | exact | abst | wrong |
| tme_luad_01ff5cf0__KNUH22 | tme | H | 7 | 0.954 | macrophage | finer | finer | exact | exact | finer | finer | finer | finer |
| tme_luad_01ff5cf0__KNUH22 | tme | H | 8 | 0.627 | CD4-positive, alpha-beta T cell | exact | exact | exact | exact | exact | exact | exact | abst |
| tme_luad_01ff5cf0__KNUH22 | tme | H | 9 | 1.000 | cDC2 | wrong | wrong | wrong | wrong | wrong | wrong | wrong | coarser |
| tme_luad_01ff5cf0__KNUH22 | tme | H | 10 | 0.736 | macrophage | finer | finer | finer | exact | abst | abst | abst | finer |
| tme_luad_01ff5cf0__KNUH22 | tme | H | 11 | 1.000 | mast cell | exact | exact | exact | exact | exact | exact | exact | wrong |
| tme_luad_01ff5cf0__KNUH22 | tme | H | 12 | 0.970 | B cell | exact | exact | exact | exact | exact | exact | exact | coarser |
| tme_luad_01ff5cf0__KNUH22 | tme | H | 13 | 0.895 | endothelial cell | exact | exact | exact | finer | exact | exact | exact | exact |
| tme_luad_01ff5cf0__KNUH22 | tme | H | 14 | 0.992 | plasma cell | exact | exact | exact | exact | exact | exact | exact | coarser |
| tme_luad_01ff5cf0__KNUH22 | tme | H | 15 | 0.943 | fibroblast | finer | finer | exact | exact | finer | finer | finer | exact |
| tme_opscc_b6b5ea88__HN481 | tme | H | 0 | 0.996 | epithelial cell | finer | finer | exact | wrong | abst | abst | finer | abst |
| tme_opscc_b6b5ea88__HN481 | tme | H | 1 | 0.903 | fibroblast | exact | exact | exact | exact | exact | exact | exact | wrong |
| tme_opscc_b6b5ea88__HN481 | tme | H | 2 | 0.998 | epithelial cell | wrong | wrong | exact | wrong | abst | abst | wrong | wrong |
| tme_opscc_b6b5ea88__HN481 | tme | H | 3 | 1.000 | epithelial cell | abst | wrong | exact | wrong | abst | abst | abst | wrong |
| tme_opscc_b6b5ea88__HN481 | tme | H | 4 | 0.905 | endothelial cell | exact | exact | exact | wrong | exact | exact | exact | exact |
| tme_opscc_b6b5ea88__HN481 | tme | H | 5 | 0.994 | epithelial cell | abst | abst | exact | wrong | abst | abst | abst | exact |
| tme_opscc_b6b5ea88__HN481 | tme | H | 6 | 1.000 | mast cell | exact | exact | exact | exact | exact | exact | exact | wrong |
| tme_opscc_b6b5ea88__HN481 | tme | H | 7 | 0.932 | myeloid cell | finer | abst | exact | finer | abst | abst | abst | finer |
| tme_opscc_b6b5ea88__HN481 | tme | H | 8 | 0.991 | plasma cell | exact | exact | exact | exact | exact | exact | exact | exact |
| tme_opscc_b6b5ea88__HN481 | tme | H | 9 | 0.993 | epithelial cell | abst | abst | abst | wrong | abst | abst | abst | abst |
| tme_opscc_b6b5ea88__HN481 | tme | H | 10 | 0.995 | epithelial cell | abst | wrong | abst | wrong | abst | abst | wrong | abst |
| tme_opscc_b6b5ea88__HN481 | tme | H | 11 | 0.995 | epithelial cell | abst | abst | abst | wrong | abst | abst | abst | abst |
| tme_opscc_b6b5ea88__HN481 | tme | H | 12 | 0.985 | B cell | exact | exact | exact | finer | exact | exact | abst | finer |
| tme_opscc_b6b5ea88__HN481 | tme | H | 13 | 0.985 | epithelial cell | abst | wrong | exact | wrong | abst | abst | wrong | exact |
| tme_opscc_b6b5ea88__HN481 | tme | H | 14 | 1.000 | epithelial cell | finer | finer | exact | wrong | abst | abst | finer | wrong |
| tme_opscc_b6b5ea88__HN481 | tme | H | 15 | 0.558 | regulatory T cell | exact | exact | coarser | exact | exact | exact | exact | wrong |
| tme_opscc_b6b5ea88__HN481 | tme | H | 16 | 0.801 | CD8-positive, alpha-beta T cell | abst | abst | exact | exact | abst | abst | abst | wrong |
| tme_opscc_b6b5ea88__HN481 | tme | H | 17 | 0.995 | pericyte | exact | exact | abst | wrong | abst | abst | abst | wrong |
| tme_opscc_b6b5ea88__HN481 | tme | H | 18 | 0.973 | plasma cell | exact | exact | exact | exact | exact | exact | exact | exact |
| tme_opscc_b6b5ea88__HN481 | tme | H | 19 | 0.998 | epithelial cell | abst | abst | exact | wrong | abst | abst | abst | wrong |
| tme_opscc_b6b5ea88__HN481 | tme | H | 20 | 0.986 | plasma cell | exact | exact | exact | exact | exact | exact | exact | exact |
| tme_opscc_b6b5ea88__HN481 | tme | H | 21 | 0.989 | myeloid cell | finer | finer | exact | finer | finer | finer | finer | finer |
| tme_breast_fbdd8c17__D0 | tme | H | 0 | 0.998 | epithelial cell | abst | abst | exact | abst | abst | abst | abst | — |
| tme_breast_fbdd8c17__D0 | tme | H | 1 | 1.000 | epithelial cell | abst | abst | exact | abst | abst | abst | abst | — |
| tme_breast_fbdd8c17__D0 | tme | H | 2 | 0.897 | epithelial cell | wrong | wrong | wrong | abst | abst | abst | wrong | — |
| tme_breast_fbdd8c17__D0 | tme | H | 3 | 0.962 | fibroblast | exact | exact | exact | abst | exact | exact | exact | — |
| tme_breast_fbdd8c17__D0 | tme | H | 4 | 0.989 | epithelial cell | abst | abst | exact | abst | abst | abst | abst | — |
| tme_breast_fbdd8c17__D0 | tme | H | 5 | 0.843 | pericyte | exact | exact | abst | exact | abst | abst | abst | — |
| tme_breast_fbdd8c17__D0 | tme | H | 6 | 0.693 | CD14-positive monocyte | wrong | wrong | wrong | wrong | abst | abst | abst | — |
| tme_breast_fbdd8c17__D0 | tme | H | 7 | 0.782 | endothelial cell | exact | finer | exact | exact | exact | exact | abst | — |
| tme_breast_fbdd8c17__D0 | tme | H | 8 | 1.000 | epithelial cell | abst | abst | exact | abst | abst | abst | abst | — |
| tme_breast_fbdd8c17__D0 | tme | H | 9 | 0.350 | T cell | exact | exact | finer | abst | exact | exact | abst | — |
| tme_breast_fbdd8c17__D0 | tme | H | 10 | 0.897 | mast cell | exact | exact | exact | exact | exact | exact | exact | — |
| inf_crohn_8f53cee7__p026 | inflammatory | H | 0 | 0.983 | T cell | finer | finer | exact | finer | finer | finer | abst | abst |
| inf_crohn_8f53cee7__p026 | inflammatory | H | 1 | 0.967 | T cell | finer | finer | abst | finer | finer | finer | finer | coarser |
| inf_crohn_8f53cee7__p026 | inflammatory | H | 2 | 0.881 | B cell | finer | exact | exact | finer | finer | finer | exact | abst |
| inf_crohn_8f53cee7__p026 | inflammatory | H | 3 | 0.643 | macrophage | exact | exact | abst | exact | abst | abst | abst | coarser |
| inf_crohn_8f53cee7__p026 | inflammatory | H | 4 | 0.983 | T cell | finer | finer | finer | finer | finer | finer | finer | coarser |
| inf_crohn_8f53cee7__p026 | inflammatory | H | 5 | 0.917 | innate lymphoid cell | exact | finer | finer | finer | exact | exact | abst | coarser |
| inf_crohn_8f53cee7__p026 | inflammatory | H | 6 | 0.639 | epithelial cell | finer | finer | abst | wrong | finer | finer | abst | exact |
| inf_crohn_8f53cee7__p026 | inflammatory | H | 7 | 0.846 | M cell of gut | wrong | abst | abst | exact | wrong | wrong | abst | wrong |
| inf_crohn_8f53cee7__p026 | inflammatory | H | 8 | 0.573 | B cell | abst | abst | abst | exact | abst | abst | abst | abst |
| inf_crohn_8f53cee7__p026 | inflammatory | H | 9 | 0.498 | germinal center B cell | abst | wrong | exact | coarser | abst | abst | wrong | abst |
| inf_crohn_8f53cee7__p026 | inflammatory | H | 10 | 0.909 | endothelial cell | finer | finer | exact | finer | abst | abst | abst | exact |
| inf_crohn_8f53cee7__p026 | inflammatory | H | 11 | 0.983 | plasma cell | exact | exact | exact | exact | exact | exact | exact | wrong |
| inf_crohn_8f53cee7__p026 | inflammatory | H | 12 | 0.875 | fibroblast | exact | exact | abst | exact | exact | abst | exact | coarser |
| inf_crohn_8f53cee7__p026 | inflammatory | H | 13 | 0.966 | plasma cell | exact | exact | exact | exact | exact | exact | exact | wrong |
| inf_crohn_8f53cee7__p026 | inflammatory | H | 14 | 1.000 | paneth cell | exact | exact | exact | exact | exact | exact | abst | wrong |
| inf_psoriasis_b796f27e__Psor3 | inflammatory | H | 0 | 1.000 | fibroblast | exact | exact | exact | exact | exact | exact | exact | — |
| inf_psoriasis_b796f27e__Psor3 | inflammatory | H | 1 | 0.988 | fibroblast | exact | exact | exact | exact | exact | exact | exact | — |
| inf_psoriasis_b796f27e__Psor3 | inflammatory | H | 2 | 0.995 | fibroblast | exact | exact | exact | exact | exact | exact | exact | — |
| inf_psoriasis_b796f27e__Psor3 | inflammatory | H | 3 | 0.971 | keratinocyte | abst | finer | exact | exact | abst | abst | finer | — |
| inf_psoriasis_b796f27e__Psor3 | inflammatory | H | 4 | 1.000 | keratinocyte | finer | finer | exact | exact | abst | abst | finer | — |
| inf_psoriasis_b796f27e__Psor3 | inflammatory | H | 5 | 0.434 | monocyte | wrong | wrong | wrong | wrong | abst | abst | wrong | — |
| inf_psoriasis_b796f27e__Psor3 | inflammatory | H | 6 | 0.998 | keratinocyte | finer | finer | exact | exact | finer | finer | finer | — |
| inf_psoriasis_b796f27e__Psor3 | inflammatory | H | 7 | 0.967 | keratinocyte | finer | finer | abst | exact | abst | abst | finer | — |
| inf_psoriasis_b796f27e__Psor3 | inflammatory | H | 8 | 0.534 | T cell | exact | exact | exact | finer | exact | exact | abst | — |
| inf_psoriasis_b796f27e__Psor3 | inflammatory | H | 9 | 0.989 | endothelial cell | finer | exact | exact | exact | finer | finer | exact | — |
| inf_psoriasis_b796f27e__Psor3 | inflammatory | H | 10 | 0.956 | pericyte | exact | wrong | abst | exact | exact | exact | wrong | — |
| inf_psoriasis_b796f27e__Psor3 | inflammatory | H | 11 | 1.000 | keratinocyte | finer | finer | exact | exact | abst | abst | finer | — |
| inf_psoriasis_b796f27e__Psor3 | inflammatory | H | 12 | 1.000 | pericyte | wrong | wrong | wrong | exact | wrong | wrong | wrong | — |
| inf_psoriasis_b796f27e__Psor3 | inflammatory | H | 13 | 0.783 | T cell | wrong | wrong | wrong | wrong | wrong | wrong | wrong | — |
| inf_psoriasis_b796f27e__Psor3 | inflammatory | H | 14 | 1.000 | pericyte | wrong | wrong | wrong | exact | wrong | wrong | wrong | — |
| inf_psoriasis_b796f27e__Psor3 | inflammatory | H | 15 | 0.975 | lymphatic endothelial cell | exact | exact | exact | exact | exact | exact | exact | — |
| inf_psoriasis_b796f27e__Psor3 | inflammatory | H | 16 | 1.000 | melanocyte of skin | coarser | coarser | wrong | coarser | coarser | coarser | coarser | — |
| sn_lung_3de0ad6d__D046 | snrna_human | H | 0 | 0.930 | monocyte | wrong | wrong | abst | finer | abst | abst | wrong | coarser |
| sn_lung_3de0ad6d__D046 | snrna_human | H | 1 | 0.984 | alveolar macrophage | exact | exact | exact | exact | exact | exact | abst | exact |
| sn_lung_3de0ad6d__D046 | snrna_human | H | 2 | 0.668 | pulmonary alveolar type 2 cell | exact | exact | exact | exact | exact | exact | exact | exact |
| sn_lung_3de0ad6d__D046 | snrna_human | H | 3 | 0.991 | pulmonary alveolar type 2 cell | exact | exact | exact | exact | exact | exact | exact | exact |
| sn_lung_3de0ad6d__D046 | snrna_human | H | 4 | 0.834 | endothelial cell | exact | finer | exact | finer | exact | exact | abst | exact |
| sn_lung_3de0ad6d__D046 | snrna_human | H | 5 | 0.983 | NK cell | exact | exact | abst | exact | exact | exact | exact | abst |
| sn_lung_3de0ad6d__D046 | snrna_human | H | 6 | 0.959 | T cell | abst | abst | exact | finer | abst | abst | abst | abst |
| sn_lung_3de0ad6d__D046 | snrna_human | H | 7 | 0.971 | mast cell | exact | exact | exact | exact | exact | exact | exact | wrong |
| sn_lung_3de0ad6d__D046 | snrna_human | H | 8 | 0.909 | macrophage | finer | finer | abst | exact | finer | finer | finer | coarser |
| sn_lung_3de0ad6d__D046 | snrna_human | H | 9 | 0.853 | pericyte | exact | exact | abst | exact | exact | exact | abst | wrong |
| sn_lung_3de0ad6d__D046 | snrna_human | H | 10 | 0.968 | dendritic cell | finer | finer | wrong | finer | finer | finer | finer | coarser |
| sn_lung_3de0ad6d__D046 | snrna_human | H | 11 | 0.755 | club cell | wrong | wrong | exact | exact | abst | abst | abst | exact |
| sn_lung_3de0ad6d__D046 | snrna_human | H | 12 | 0.997 | pulmonary alveolar type 1 cell | exact | exact | exact | exact | exact | exact | exact | exact |
| sn_lung_3de0ad6d__D046 | snrna_human | H | 13 | 0.986 | endothelial cell | exact | finer | exact | finer | exact | exact | abst | exact |
| sn_lung_3de0ad6d__D046 | snrna_human | H | 14 | 0.552 | fibroblast | wrong | wrong | wrong | wrong | abst | abst | abst | exact |
| sn_lung_3de0ad6d__D046 | snrna_human | H | 15 | 0.974 | fibroblast | finer | finer | abst | finer | finer | finer | finer | exact |
| sn_lung_3de0ad6d__D046 | snrna_human | H | 16 | 0.980 | fibroblast | finer | exact | exact | finer | finer | finer | exact | exact |
| sn_lung_3de0ad6d__D046 | snrna_human | H | 17 | 1.000 | B cell | exact | exact | exact | finer | exact | exact | abst | coarser |
| sn_lung_3de0ad6d__D046 | snrna_human | H | 18 | 1.000 | B cell | wrong | wrong | wrong | wrong | wrong | wrong | wrong | coarser |
| sn_lung_3de0ad6d__D046 | snrna_human | H | 19 | 1.000 | endothelial cell | finer | finer | wrong | finer | finer | finer | abst | exact |
| sn_kidney_13a027de__control_3 | snrna_human | H | 0 | 0.953 | kidney proximal convoluted tubule epithelial cell | coarser | coarser | wrong | — | coarser | coarser | coarser | coarser |
| sn_kidney_13a027de__control_3 | snrna_human | H | 1 | 0.944 | kidney proximal convoluted tubule epithelial cell | coarser | coarser | wrong | — | coarser | coarser | coarser | coarser |
| sn_kidney_13a027de__control_3 | snrna_human | H | 2 | 0.835 | kidney proximal straight tubule epithelial cell | coarser | coarser | wrong | — | coarser | coarser | coarser | coarser |
| sn_kidney_13a027de__control_3 | snrna_human | H | 3 | 0.534 | proximal tubule cell | wrong | wrong | abst | — | abst | abst | wrong | wrong |
| sn_kidney_13a027de__control_3 | snrna_human | H | 4 | 1.000 | endothelial cell | finer | finer | exact | — | abst | abst | finer | exact |
| sn_kidney_13a027de__control_3 | snrna_human | H | 5 | 0.294 | kidney proximal convoluted tubule epithelial cell | abst | abst | wrong | — | abst | abst | abst | coarser |
| sn_kidney_13a027de__control_3 | snrna_human | H | 6 | 0.994 | kidney loop of Henle thick ascending limb epithelial cell | exact | exact | exact | — | exact | exact | exact | coarser |
| sn_kidney_13a027de__control_3 | snrna_human | H | 7 | 0.968 | distal convoluted tubule cell | exact | exact | exact | — | exact | exact | exact | exact |
| sn_kidney_13a027de__control_3 | snrna_human | H | 8 | 0.994 | kidney loop of Henle thick ascending limb epithelial cell | exact | exact | exact | — | exact | exact | exact | wrong |
| sn_kidney_13a027de__control_3 | snrna_human | H | 9 | 0.559 | collecting duct principal cell | exact | exact | coarser | — | exact | exact | abst | coarser |
| sn_kidney_13a027de__control_3 | snrna_human | H | 10 | 0.958 | collecting duct intercalated cell | exact | exact | wrong | — | exact | exact | exact | finer |
| sn_kidney_13a027de__control_3 | snrna_human | H | 11 | 0.993 | endothelial cell | exact | finer | exact | — | exact | exact | abst | exact |
| sn_kidney_13a027de__control_3 | snrna_human | H | 12 | 1.000 | leukocyte | finer | finer | wrong | — | abst | abst | finer | exact |

Notes: Sp., species (H = human, M = mouse); Cl., Leiden cluster ID; ATA, AnnoTuneAgent v0.2.8 (corresponding to TSV column prefix v15final_*). GPTCelltype categories were scored after post hoc mapping of its free-text labels (Supplementary Table S1). Each outcome category is mapped to four binary indicators (ex, cl, wr, cal) in supplementary_cluster_predictions_all16.tsv (46 columns total): exact = (1, 1, 0, 1); finer and coarser = (0, 1, 0, 1); wrong = (0, 0, 1, 1); abst = (0, 0, 0, 0). Finer and coarser share the same indicator values. An em dash denotes datasets outside a method's coverage.

**Supplementary Table S3. Complete dataset ID inventory across all 362 training (276), validation (37), frozen-test (35), and TME-development (14) datasets for zero-overlap verification (source: supplementary_dataset_splits.tsv).**

| **Split** | **Dataset ID** | **Species** | **Rows (n)** |
| --- | --- | --- | --- |
| train | 0129dbd9-a7d3-4f6b-96b9-1da155a93748 | human | 121 |
| train | 019c7af2-c827-4454-9970-44d5e39ce068 | human | 7 |
| train | 01b84709-139c-4485-98a9-6e14c58fbbf6 | human | 89 |
| train | 02792605-4760-4023-82ad-40fc4458a5db | human | 69 |
| train | 06ef6b36-6c9b-4e10-8a94-d0baf274276e | human | 92 |
| train | 07760522-707a-4a1c-8891-dbd1226d6b27 | human | 15 |
| train | 09b518f9-da64-44cc-aec8-70a89d55611f | human | 53 |
| train | 0b4a15a7-4e9e-4555-9733-2423e5c66469 | human | 88 |
| train | 12967895-3d58-4e93-be2c-4e1bcf4388d5 | mouse | 55 |
| train | 12c3efd8-d515-42e6-b93c-4961e599d524 | human | 18 |
| train | 15d374d6-0dfd-4d8e-ade7-81f73dc921ee | human | 28 |
| train | 1873a18a-66fd-4a4d-8277-a872c93f5b59 | human | 13 |
| train | 19f1bec6-eeb7-4133-accc-992d745fef89 | human | 32 |
| train | 1a9f3b38-b86d-416d-bbdc-9058ad3ff42d | human | 67 |
| train | 1ab4ebbc-18d6-4838-89c2-cdc5b10accfb | human | 6 |
| train | 1b9d8702-5af8-4142-85ed-020eb06ec4f6 | human | 80 |
| train | 1c739a3e-c3f5-49d5-98e0-73975e751201 | human | 21 |
| train | 1e6a6ef9-7ec9-4c90-bbfb-2ad3c3165fd1 | human | 72 |
| train | 23f77ae6-10af-4307-b136-76b26654ae7d | mouse | 99 |
| train | 248cf7bf-508b-4c28-a2fd-cabe2ab956aa | human | 17 |
| train | 25818bf7-e2a7-41ec-8ff2-bc369c0ff4f5 | mouse | 79 |
| train | 2a262b59-7936-4ecd-b656-248247a0559f | mouse | 68 |
| train | 2a65bd41-4a3f-42f4-98b2-c53962811152 | human | 6 |
| train | 2adb1f8a-a6b1-4909-8ee8-484814e2d4bf | human | 100 |
| train | 30c2a6fd-d547-460f-a5e7-44c62a2af7ad | human | 39 |
| train | 322c816f-608a-4da1-99c4-36ca4ad45146 | human | 97 |
| train | 3294d050-6eeb-4a00-b24c-71aacc9b777f | human | 73 |
| train | 343ff97c-85df-494b-8400-beb937618611 | human | 24 |
| train | 34f5307e-7b4d-4a48-b68f-2ba844c6414b | human | 95 |
| train | 350237e0-9f48-4cbd-9140-3b44495549f3 | human | 46 |
| train | 37b21763-7f0f-41ae-9001-60bad6e2841d | human | 161 |
| train | 3a702020-cf66-4ef5-9d11-4a5e835b7efb | human | 25 |
| train | 3bbb6cf9-72b9-41be-b568-656de6eb18b5 | mouse | 65 |
| train | 3c364ffe-d599-44d5-a77f-6c5fd7038cf6 | human | 115 |
| train | 3c75a463-6a87-4132-83a8-c3002624394d | human | 15 |
| train | 43a1506b-aa9e-46a3-b288-d210f4595ddf | human | 17 |
| train | 47e00f43-6176-44a5-b4d1-f88a1920fcab | human | 9 |
| train | 48b37086-25f7-4ecd-be66-f5bb378e3aea | mouse | 309 |
| train | 4a5b00e0-1ba3-4fd4-af89-d3512eb20720 | human | 16 |
| train | 4c4cfb38-c2af-4524-8ef8-bbcf1b6e2670 | mouse | 83 |
| train | 4dd00779-7f73-4f50-89bb-e2d3c6b71b18 | human | 52 |
| train | 535e9336-2d8d-43c3-944d-bcbebe20df8a | human | 74 |
| train | 5500c673-1610-40a0-86d9-64d987ae50e6 | human | 88 |
| train | 5695d556-974e-4d92-9e99-5f61b8695313 | mouse | 28 |
| train | 58b01044-c5e5-4b0f-8a2d-6ebf951e01ff | mouse | 137 |
| train | 58f43044-cd3c-42b8-bc0b-3498eb236359 | human | 10 |
| train | 5af90777-6760-4003-9dba-8f945fec6fdf | human | 47 |
| train | 5bc42b88-bb76-4954-927b-8bb7369adc64 | human | 80 |
| train | 5e57cd50-8e42-42d6-940d-5c1660d06864 | human | 177 |
| train | 5ed90bc0-12f3-4354-b314-0ce0dbb96458 | human | 106 |
| train | 644a578d-ffdc-446b-9679-e7ab4c919c13 | human | 49 |
| train | 65badd7a-9262-4fd1-9ce2-eb5dc0ca8039 | human | 36 |
| train | 67b6b9ac-b841-42ce-b2d4-ed2ec12327bd | human | 99 |
| train | 68b6114f-e990-4033-bfb3-c35536633aaa | human | 46 |
| train | 6c6b4c47-096d-4084-97e7-714ee10c556c | mouse | 46 |
| train | 6ceeaa86-9ceb-4582-b390-6d4dd6ff0572 | human | 45 |
| train | 70e4f35b-c98c-45a1-9aa9-2053b07315dd | human | 52 |
| train | 731e0ae7-e600-470f-a6dc-8c35c28d6c3d | mouse | 75 |
| train | 7b20c613-9add-43d1-87e9-defd3d9b9f8c | human | 64 |
| train | 7b6bab5a-f9c4-4a56-9ed4-3b9079b14867 | mouse | 107 |
| train | 8058d760-09e6-4bdd-86a1-36917ffca3ef | human | 34 |
| train | 829a3cd1-a466-49f1-b2e9-d3f6b7f392e2 | human | 4 |
| train | 8560f809-5794-484e-9152-b63efa91d134 | human | 31 |
| train | 856c1b98-5727-49da-bf0f-151bdb8cb056 | human | 25 |
| train | 881e0e6b-a185-45f1-9b56-81606e91e7ff | human | 90 |
| train | 89840cec-5734-455d-b68e-34d27650e148 | mouse | 170 |
| train | 8b2e5453-faf7-46ea-9073-aea69b283cb7 | human | 23 |
| train | 8d73847b-33e7-48f0-837f-e3e6579bf12d | human | 29 |
| train | 8f4f8502-9170-4ac2-9707-3b6985ebfe5f | human | 74 |
| train | 8fcf0ccc-67b2-43a3-90be-075f85169bef | human | 32 |
| train | 98e5ea9f-16d6-47ec-a529-686e76515e39 | mouse | 172 |
| train | 9968be68-ab65-4a38-9e1a-c9b6abece194 | human | 85 |
| train | 9df60c57-fdf3-4e93-828e-fe9303f20438 | human | 48 |
| train | 9fddb063-056d-4202-8b8a-4b0ee531d3ce | human | 83 |
| train | a13bda79-9134-46c9-9ed1-a2858be9aafe | mouse | 13 |
| train | a2da8d7b-54a8-47d1-a0d3-aafcd0535f00 | mouse | 117 |
| train | a4157949-6f2a-40e2-b960-63f6e2bde918 | human | 41 |
| train | a5ab6cde-46d4-4667-9b32-cfce54fa7a4e | mouse | 2 |
| train | a9bedd04-51cb-42ad-83fe-cd749de71f1b | human | 13 |
| train | aa369999-a034-4ad9-b459-8a93c86ea77b | human | 93 |
| train | ab326369-b63c-48d8-8a7f-82ffa0df7002 | human | 25 |
| train | acae7679-d077-461c-b857-ee6ccfeb267f | human | 18 |
| train | afae4675-434d-4e89-b5ce-2854c9dc38a3 | human | 82 |
| train | b07e5164-baf6-43d2-bdba-5a249d0da879 | human | 29 |
| train | b2dda353-0c96-42df-8dcd-1ea7429a6feb | human | 4 |
| train | b6ee0939-b5b9-4e03-9d69-96fb6bf5d434 | human | 16 |
| train | b7efc0ba-9136-4f3f-adb2-d07849e59a3d | human | 68 |
| train | b8342509-75c7-463a-9829-f39eba78f366 | mouse | 43 |
| train | bd65a70f-b274-4133-b9dd-0d1431b6af34 | human | 79 |
| train | bedee313-cbf4-44a5-a0cd-2ca5bb2068dc | mouse | 109 |
| train | c05fb583-eb2f-4e3a-8e74-f9bd6414e418 | human | 6 |
| train | c14c54f8-85d8-45db-9de7-6ab572cc748a | mouse | 45 |
| train | c7775e88-49bf-4ba2-a03b-93f00447c958 | human | 67 |
| train | ca46ffe6-0a26-4d8d-82fa-81722daf1102 | human | 176 |
| train | cd2f23c1-aef1-48ae-8eb4-0bcf124e567d | human | 97 |
| train | cd4c96bb-ad66-4e83-ba9e-a7df8790eb12 | human | 65 |
| train | cda2c8cd-be1c-42e5-b2cd-162caa1c4ce7 | human | 133 |
| train | d18736c3-6292-4379-919a-d6d973204c87 | human | 18 |
| train | d3d4baff-d142-4f13-acc6-96a4ef6a3e95 | human | 8 |
| train | d567b692-c374-4628-a508-8008f6778f22 | human | 126 |
| train | d973ea15-3722-4bc8-a0e8-1d956d26e203 | human | 36 |
| train | db83a61c-64d9-4266-bfcb-3d1469e42824 | mouse | 88 |
| train | dcfd4feb-18a3-4b30-81d7-1b0c544a8ab3 | mouse | 15 |
| train | ddb22b3d-a75c-4dd1-9730-dff7fc8ca530 | human | 37 |
| train | de5416ef-bbfa-41f3-99d4-01a3554173f5 | human | 56 |
| train | de985818-285f-4f59-9dbd-d74968fddba3 | human | 122 |
| train | dea717d4-7bc0-4e46-950f-fd7e1cc8df7d | human | 120 |
| train | e04daea4-4412-45b5-989e-76a9be070a89 | human | 67 |
| train | e056b20b-bb29-40c8-afd4-03124cf828a8 | mouse | 135 |
| train | e2808a6e-e2ea-41b9-b38c-4a08f1677f02 | human | 27 |
| train | e3cc5b85-62ec-4add-bee3-73c8fd11e59d | human | 8 |
| train | e3ed2ba4-edf5-40ac-8750-8a417ad1eefe | human | 75 |
| train | e522d2cd-7927-4e59-a4ed-064009569279 | human | 91 |
| train | e595c979-c2de-4dad-8c02-8334a8e56de6 | human | 84 |
| train | e7c5ba7e-4be0-4696-af50-a07d0dc7aac5 | human | 110 |
| train | e84f2780-51e8-4cfa-8aa0-13bbfef677c7 | human | 165 |
| train | eb499fd8-7000-419f-8854-926b9b61b11f | human | 226 |
| train | ee195b7d-184d-4dfa-9b1c-51a7e601ac11 | human | 69 |
| train | f0f0d7c4-3bec-428e-9539-c99d36548d96 | human | 84 |
| train | f14bc322-1322-4184-8d16-409557525ea5 | human | 75 |
| train | f512b8b6-369d-4a85-a695-116e0806857f | human | 76 |
| train | f7ca7eb9-0919-4eba-99a1-21ba382b4174 | human | 43 |
| train | f9034091-2e8f-4ac6-9874-e7b7eb566824 | human | 27 |
| train | fe4b89d5-461e-440c-a5a8-621b37b122c0 | human | 83 |
| train | fe7aae33-6f7c-41a5-8d29-9996a9ddf1ab | human | 29 |
| train | local:andrews2024_liver_immune.h5ad | human | 33 |
| train | local:brain_atlas_v1_nonneuronal.h5ad | human | 33 |
| train | local:cortex_development_science2023.h5ad | human | 23 |
| train | local:elmentaite2021_intestine.h5ad | human | 19 |
| train | local:immune_health_2025_b_plasma.h5ad | human | 5 |
| train | local:immune_health_2025_dc.h5ad | human | 4 |
| train | local:immune_health_2025_other.h5ad | human | 4 |
| train | local:king2021_tonsil.h5ad | human | 11 |
| train | local:kong2023_colon_epithelium.h5ad | human | 2 |
| train | local:liu2023_skin_psoriasis.h5ad | human | 15 |
| train | local:lncs2025_lymph_node.h5ad | human | 9 |
| train | local:lungmap_mouse_developing_lung.h5ad | mouse | 3 |
| train | local:macparland2018_liver.h5ad | human | 2 |
| train | local:mouse_brain_aging.h5ad | mouse | 1 |
| train | local:mouse_cns_border_immune.h5ad | mouse | 48 |
| train | local:mouse_gut_immune.h5ad | mouse | 18 |
| train | local:mouse_islet.h5ad | mouse | 1 |
| train | local:mouse_kidney_atlas.h5ad | mouse | 13 |
| train | local:mouse_mi_multitissue.h5ad | mouse | 37 |
| train | local:mouse_perinatal_heart.h5ad | mouse | 14 |
| train | local:mouse_small_intestine_epithelium.h5ad | mouse | 1 |
| train | local:muraro2016_pancreas.h5ad | human | 3 |
| train | local:scalebio_pbmc.h5ad | human | 7 |
| train | local:tms_bone_marrow_10x.h5ad | mouse | 3 |
| train | local:tms_spleen_10x.h5ad | mouse | 34 |
| train | local:travaglini2020_lung_10x.h5ad | human | 7 |
| train | local:trevino2021_postnatal_brain.h5ad | human | 35 |
| train | local:ts2_Bladder.h5ad | human | 9 |
| train | local:ts2_Blood.h5ad | human | 7 |
| train | local:ts2_Bone_Marrow.h5ad | human | 4 |
| train | local:ts2_Ear.h5ad | human | 1 |
| train | local:ts2_Eye.h5ad | human | 6 |
| train | local:ts2_Fat.h5ad | human | 7 |
| train | local:ts2_Heart.h5ad | human | 5 |
| train | local:ts2_Large_Intestine.h5ad | human | 1 |
| train | local:ts2_Lymph_Node.h5ad | human | 4 |
| train | local:ts2_Mammary.h5ad | human | 9 |
| train | local:ts2_Muscle.h5ad | human | 4 |
| train | local:ts2_Ovary.h5ad | human | 1 |
| train | local:ts2_Pancreas.h5ad | human | 4 |
| train | local:ts2_Prostate.h5ad | human | 6 |
| train | local:ts2_Salivary_Gland.h5ad | human | 6 |
| train | local:ts2_Skin.h5ad | human | 7 |
| train | local:ts2_Small_Intestine.h5ad | human | 3 |
| train | local:ts2_Spleen.h5ad | human | 6 |
| train | local:ts2_Stomach.h5ad | human | 7 |
| train | local:ts2_Testis.h5ad | human | 3 |
| train | local:ts2_Thymus.h5ad | human | 4 |
| train | local:ts2_Tongue.h5ad | human | 8 |
| train | local:ts2_Trachea.h5ad | human | 4 |
| train | local:ts2_Uterus.h5ad | human | 3 |
| train | local:ts2_Vasculature.h5ad | human | 5 |
| train | local:v9d_human_thymus.h5ad | human | 12 |
| train | local:v9d_mouse_sln111.h5ad | mouse | 32 |
| train | local:v9d_mouse_sln208.h5ad | mouse | 28 |
| train | local:v9d_mouse_thymus.h5ad | mouse | 1 |
| train | local_bf:andrews2024_liver_immune | human | 8 |
| train | local_bf:bach2017_mouse_mammary | mouse | 5 |
| train | local_bf:cowan2020_human_fovea | human | 8 |
| train | local_bf:elmentaite2021_intestine | human | 49 |
| train | local_bf:emont2022_mouse_wat | mouse | 1 |
| train | local_bf:fan2019_human_ovary | human | 6 |
| train | local_bf:he2022_human_fetal_lung_epithelium | human | 8 |
| train | local_bf:immune_health_2025_dc | human | 7 |
| train | local_bf:jardine2021_fetal_cd34 | human | 8 |
| train | local_bf:king2021_tonsil | human | 5 |
| train | local_bf:kong2023_colon_epithelium | human | 11 |
| train | local_bf:liu2023_skin_psoriasis | human | 6 |
| train | local_bf:lukassen2020_human_lung | human | 2 |
| train | local_bf:lungmap_mouse_developing_lung | mouse | 11 |
| train | local_bf:macparland2018_liver | human | 11 |
| train | local_bf:mimpen2025_human_quadriceps_tendon | human | 3 |
| train | local_bf:mouse_brain_aging | mouse | 5 |
| train | local_bf:mouse_cns_border_immune | mouse | 10 |
| train | local_bf:mouse_gut_immune | mouse | 24 |
| train | local_bf:mouse_islet | mouse | 8 |
| train | local_bf:mouse_kidney_atlas | mouse | 34 |
| train | local_bf:mouse_mi_multitissue | mouse | 46 |
| train | local_bf:mouse_small_intestine_epithelium | mouse | 1 |
| train | local_bf:muraro2016_pancreas | human | 6 |
| train | local_bf:oliver2024_human_stomach | human | 18 |
| train | local_bf:scalebio_pbmc | human | 17 |
| train | local_bf:sharma2020_mouse_drg | mouse | 2 |
| train | local_bf:tms_bone_marrow_10x | mouse | 30 |
| train | local_bf:tms_spleen_10x | mouse | 12 |
| train | local_bf:travaglini2020_lung_10x | human | 13 |
| train | local_bf:zhang2023_human_limb | human | 10 |
| train | mix_v10_2:king2021_tonsil | human | 60 |
| train | mix_v10_2:kong2023_colon_epithelium | human | 2 |
| train | mix_v10_2:liu2023_skin_psoriasis | human | 53 |
| train | mix_v10_2:lungmap_mouse_developing_lung | mouse | 23 |
| train | mix_v10_2:macparland2018_liver | human | 50 |
| train | mix_v10_2:mouse_cns_border_immune | mouse | 25 |
| train | mix_v10_2:mouse_gut_immune | mouse | 26 |
| train | mix_v10_2:mouse_islet | mouse | 17 |
| train | mix_v10_2:mouse_perinatal_heart | mouse | 73 |
| train | mix_v10_2:muraro2016_pancreas | human | 55 |
| train | tme_atlas:E-MTAB-10043 | mouse | 27 |
| train | tme_atlas:GSE136246 | mouse | 27 |
| train | tme_atlas:GSE141526 | human | 16 |
| train | tme_atlas:GSE144236 | human | 18 |
| train | tme_atlas:GSE149180 | mouse | 23 |
| train | tme_atlas:GSE151426 | mouse | 39 |
| train | tme_atlas:GSE152048 | human | 19 |
| train | tme_atlas:GSE155698 | human | 26 |
| train | tme_atlas:GSE161529 | human | 14 |
| train | tme_atlas:GSE162454 | human | 24 |
| train | tme_atlas:GSE165534 | mouse | 30 |
| train | tme_atlas:GSE171336 | mouse | 34 |
| train | tme_atlas:GSE172334 | mouse | 26 |
| train | tme_atlas:GSE172577 | human | 30 |
| train | tme_atlas:GSE173682 | human | 29 |
| train | tme_atlas:GSE174182 | mouse | 38 |
| train | tme_atlas:GSE179041 | mouse | 38 |
| train | tme_atlas:GSE179705 | mouse | 36 |
| train | tme_atlas:GSE180859 | mouse | 28 |
| train | tme_atlas:GSE182388 | mouse | 17 |
| train | tme_atlas:GSE184362 | human | 30 |
| train | tme_atlas:GSE188711 | human | 35 |
| train | tme_atlas:GSE190597 | human | 40 |
| train | tme_atlas:GSE191288 | human | 31 |
| train | tme_atlas:GSE193304 | human | 24 |
| train | tme_atlas:GSE193581 | human | 28 |
| train | tme_atlas:GSE196756 | human | 42 |
| train | tme_atlas:GSE199515 | mouse | 37 |
| train | tme_atlas:GSE200972 | human | 35 |
| train | tme_atlas:GSE200997 | human | 25 |
| train | tme_atlas:GSE203360 | human | 14 |
| train | tme_atlas:GSE205263 | mouse | 40 |
| train | tme_atlas:GSE205506 | human | 38 |
| train | tme_atlas:GSE207493 | human | 27 |
| train | tme_atlas:GSE208653 | human | 30 |
| train | tme_atlas:GSE210358 | mouse | 17 |
| train | tme_atlas:GSE210750 | human | 22 |
| train | tme_atlas:GSE213567 | mouse | 40 |
| train | tme_atlas:GSE217517 | human | 39 |
| train | tme_atlas:GSE220540 | mouse | 31 |
| train | tme_atlas:GSE222315 | human | 34 |
| train | tme_atlas:GSE222556 | human | 31 |
| train | tme_atlas:GSE225381 | mouse | 28 |
| train | tme_atlas:GSE228945 | mouse | 43 |
| train | tme_atlas:GSE228965 | mouse | 40 |
| train | tme_atlas:GSE229226 | mouse | 6 |
| train | tme_atlas:GSE247072 | mouse | 28 |
| train | tme_atlas:GSE247228 | mouse | 27 |
| train | tme_atlas:GSE260953 | human | 31 |
| train | tme_atlas:GSE277524 | human | 39 |
| train | tme_atlas:GSE279998 | human | 34 |
| train | tme_atlas:GSE280982 | human | 31 |
| train | tme_atlas:GSE285359 | mouse | 32 |
| train | tme_atlas:GSE303696 | mouse | 38 |
| val | 093d3bfe-6f0f-4ac0-a7a1-829f94d0a49f | human | 26 |
| val | 0b75c598-0893-4216-afe8-5414cab7739d | human | 28 |
| val | 1229ecc2-b067-4664-91da-0251aec31574 | mouse | 32 |
| val | 16023185-de21-4c0d-a9c8-73abdd52d142 | human | 23 |
| val | 18e2a8c5-33f7-455e-a58a-b2ba6921db27 | human | 13 |
| val | 2a498ace-872a-4935-984b-1afa70fd9886 | human | 7 |
| val | 31f657dc-1875-4c4b-a5ca-ce63b3ef3a82 | human | 31 |
| val | 35081d47-99bf-4507-9541-735428df9a9f | mouse | 63 |
| val | 364bd0c7-f7fd-48ed-99c1-ae26872b1042 | human | 13 |
| val | 37a17b78-4864-4a42-b67b-31c00962795a | human | 48 |
| val | 3dc61ca1-ce40-46b6-8337-f27260fd9a03 | human | 19 |
| val | 3e524d45-2265-4440-b903-3c30d51a0b17 | human | 26 |
| val | 456e8b9b-f872-488b-871d-94534090a865 | human | 15 |
| val | 53d208b0-2cfd-4366-9866-c3c6114081bc | human | 26 |
| val | 55003f67-c494-46f1-83fb-902745646379 | human | 19 |
| val | 5ce42b38-d867-487f-9b40-e8bb00b21d0b | human | 16 |
| val | 5d6d404a-86f9-419e-9928-56276904819c | mouse | 27 |
| val | 6725ee8e-ef5b-4e68-8901-61bd14a1fe73 | human | 4 |
| val | 74cff64f-9da9-4b2a-9b3b-8a04a1598040 | human | 7 |
| val | 86282760-5099-4c71-8cdd-412dcbbbd0b9 | human | 8 |
| val | 8c42cfd0-0b0a-46d5-910c-fc833d83c45e | human | 35 |
| val | 8e47ed12-c658-4252-b126-381df8d52a3d | human | 30 |
| val | 9ea768a2-87ab-46b6-a73d-c4e915f25af3 | human | 19 |
| val | 9f1a899f-05a0-44c5-8aa9-39df61ae4324 | human | 48 |
| val | acd544d0-4d8b-46c7-98b3-fc48f7e6fdb7 | human | 11 |
| val | b46237d1-19c6-4af2-9335-9854634bad16 | human | 26 |
| val | b61a921b-7fa3-4b42-b455-aaaf32447920 | human | 28 |
| val | c2a461b1-0c15-4047-9fcb-1f966fe55100 | human | 23 |
| val | cf83c98a-3791-4537-bbde-a719f6d73c13 | human | 27 |
| val | d7f5d8d0-6150-48d7-b094-c34286ad11a1 | human | 9 |
| val | e067e5ca-e53e-485f-aa8e-efd5435229c8 | human | 25 |
| val | e0ed3c55-aff6-4bb7-b6ff-98a2d90b890c | mouse | 12 |
| val | ebc2e1ff-c8f9-466a-acf4-9d291afaf8b3 | human | 11 |
| val | ec6ceff8-c8bc-488d-b6bf-30df2fa92169 | human | 15 |
| val | f1606894-59df-4794-a37f-baa7c6fb6de1 | human | 29 |
| val | f5be9ed2-5d41-4a52-91e4-4ff24ff84900 | human | 29 |
| val | f641d68a-e877-4bb8-afd7-b8fa3921d461 | human | 40 |
| frozen_test | 047d57f2-4d14-45de-aa98-336c6f583750 | mouse | 13 |
| frozen_test | 12445b6d-4657-47d7-af4f-06f5a6bc6887 | mouse | 15 |
| frozen_test | 12990215-ad1a-4106-8536-7388327a616f | mouse | 35 |
| frozen_test | 19053a82-9c89-4fb8-bd19-d7b1800b0b7b | human | 28 |
| frozen_test | 1a2e3350-28a8-4f49-b33c-5b67ceb001f6 | human | 28 |
| frozen_test | 1f1c5c14-5949-4c81-b28e-b272e271b672 | human | 39 |
| frozen_test | 29244e1d-02e6-4133-b411-516ef7474638 | human | 22 |
| frozen_test | 42bb7f78-cef8-4b0d-9bba-50037d64d8c1 | mouse | 18 |
| frozen_test | 4ed927e9-c099-49af-b8ce-a2652d069333 | human | 29 |
| frozen_test | 574e9f9e-f8b4-41ef-bf19-89a9964fd9c7 | human | 12 |
| frozen_test | 595c9010-99ec-462d-b6a1-2b2fe5407871 | human | 12 |
| frozen_test | 5c97eeeb-7e52-44b3-b010-b832b1f5424c | human | 47 |
| frozen_test | 61af564d-e5ea-4d34-a0f3-2668a00db376 | human | 32 |
| frozen_test | 79a2344d-eddd-45b1-b376-39eddfab1899 | mouse | 42 |
| frozen_test | 7be2824e-d62a-42ef-9169-084555c6df87 | mouse | 21 |
| frozen_test | 80a2c5b6-02e7-4fc0-9f12-179f5247c1bc | human | 18 |
| frozen_test | 84cfa5aa-a0d1-415e-ac47-eb66c9cf8170 | human | 42 |
| frozen_test | 867757c1-3b1a-49d9-a0cd-17767eb160cc | human | 29 |
| frozen_test | 8e5978bd-0e48-4a09-a92d-fa2985059f05 | human | 4 |
| frozen_test | 8ef06ea4-8d0f-4303-a652-7d4604402b1f | human | 32 |
| frozen_test | 8f3e7fcf-0b16-4a29-a5f1-a7a8b267d689 | human | 27 |
| frozen_test | 99e317c0-1fab-4f73-b511-859e752fd1c3 | human | 39 |
| frozen_test | a12ccb9b-4fbe-457d-8590-ac78053259ef | human | 33 |
| frozen_test | a48343a2-7570-49d0-8849-9db6c21dffcb | mouse | 3 |
| frozen_test | b3c9904b-2ffd-4038-8620-ee1c5b072e9c | human | 20 |
| frozen_test | b6f472f1-a58d-43a7-a898-2d6822a0b2b2 | mouse | 41 |
| frozen_test | d4e69e01-3ba2-4d6b-a15d-e7048f78f22e | human | 24 |
| frozen_test | d68a8b48-abf0-4bd5-8834-155d34ec448a | human | 19 |
| frozen_test | d8da613f-e681-4c69-b463-e94f5e66847f | human | 27 |
| frozen_test | d967b47c-a9e6-4337-b2f4-977f690cb67f | human | 40 |
| frozen_test | e51bae9a-c747-4b64-904a-4da7cda218ab | human | 39 |
| frozen_test | e6dad530-418b-47f9-af6e-472e56a7b314 | human | 78 |
| frozen_test | edc8d3fe-153c-4e3d-8be0-2108d30f8d70 | human | 12 |
| frozen_test | f7c1c579-2dc0-47e2-ba19-8165c5a0e353 | human | 30 |
| frozen_test | fd072bc3-2dfb-46f8-b4e3-467cb3223182 | human | 49 |
| tme_ood_test | tme_atlas:E-MTAB-10607 | human | 28 |
| tme_ood_test | tme_atlas:GSE141017 | mouse | 22 |
| tme_ood_test | tme_atlas:GSE152938 | human | 19 |
| tme_ood_test | tme_atlas:GSE181907 | human | 19 |
| tme_ood_test | tme_atlas:GSE198315 | human | 26 |
| tme_ood_test | tme_atlas:GSE198337 | mouse | 11 |
| tme_ood_test | tme_atlas:GSE205013 | human | 25 |
| tme_ood_test | tme_atlas:GSE217846 | mouse | 27 |
| tme_ood_test | tme_atlas:GSE222901 | mouse | 26 |
| tme_ood_test | tme_atlas:GSE229168 | mouse | 24 |
| tme_ood_test | tme_atlas:GSE274934 | human | 26 |
| tme_ood_test | tme_atlas:GSE277165 | human | 23 |
| tme_ood_test | tme_atlas:GSE277268 | mouse | 13 |
| tme_ood_test | tme_atlas:GSE290927 | human | 27 |

Notes: Total 362 dataset IDs (264 human, 98 mouse): 197 CELLxGENE UUIDs [32] (125 training, all 37 validation, and all 35 frozen-test datasets), 68 GEO/ArrayExpress TME-atlas accessions (54 training and all 14 TME-development datasets), and 97 training-only local public-atlas entries (56 local:, 31 local_bf: backfill, and 10 mix_v10_2: synthetic cross-lineage mixture entries derived from 67 unique public .h5ad studies). The inventory totals 13,383 cluster rows: train = 276 datasets (11,200 rows), val = 37 datasets (868 rows), frozen_test = 35 datasets (999 rows), and tme_ood_test = 14 datasets (316 rows). The validation and frozen-test sets consist exclusively of CELLxGENE datasets, and the TME development set consists exclusively of GEO/ArrayExpress accessions; local-atlas entries appear only in training, and no dataset ID crosses splits. No dataset ID in this inventory overlaps with the 16 independent benchmark datasets.

**Supplementary Table S4. Untuned versus fine-tuned Qwen3.5-4B ablation on all 16 dataset-ID-disjoint benchmarks (235 judged clusters, full CL DAG scoring): overall outcomes and per-dataset breakdown.**

| **Method / dataset (*n* judged)** | **Exact** | **CL-Right** | **Wrong** | **Abstain** | **Named** | **Precision** |
| --- | --- | --- | --- | --- | --- | --- |
| Untuned 4B (threshold 0.75) | 68 (28.9%) | 100 (42.6%) | 25 | 110 (46.8%) | 125 (53.2%) | 80.0% |
| Untuned 4B (threshold 0.0) | 80 (34.0%) | 131 (55.7%) | 41 | 63 (26.8%) | 172 (73.2%) | 76.2% |
| **AnnoTuneAgent local (fine-tuned, threshold 0.75)** | **104 (44.3%)** | **146 (62.1%)** | **16** | **73 (31.1%)** | **162 (68.9%)** | **90.1%** |
| marker_only (no LLM) | 93 (39.6%) | 136 (57.9%) | 29 | 70 (29.8%) | 165 (70.2%) | 82.4% |
| **PBMC P1 (*n* = 13)** | | | | | | |
| Untuned 4B (threshold 0.75) | 9 (69.2%) | 9 (69.2%) | 1 | 3 (23.1%) | 10 (76.9%) | 90.0% |
| Untuned 4B (threshold 0.0) | 7 (53.8%) | 8 (61.5%) | 2 | 3 (23.1%) | 10 (76.9%) | 80.0% |
| AnnoTuneAgent local (fine-tuned) | 8 (61.5%) | 12 (92.3%) | 1 | 0 (0.0%) | 13 (100.0%) | 92.3% |
| marker_only (no LLM) | 9 (69.2%) | 11 (84.6%) | 0 | 2 (15.4%) | 11 (84.6%) | 100.0% |
| **PBMC P8 (*n* = 12)** | | | | | | |
| Untuned 4B (threshold 0.75) | 3 (25.0%) | 7 (58.3%) | 0 | 5 (41.7%) | 7 (58.3%) | 100.0% |
| Untuned 4B (threshold 0.0) | 6 (50.0%) | 8 (66.7%) | 1 | 3 (25.0%) | 9 (75.0%) | 88.9% |
| AnnoTuneAgent local (fine-tuned) | 8 (66.7%) | 11 (91.7%) | 1 | 0 (0.0%) | 12 (100.0%) | 91.7% |
| marker_only (no LLM) | 6 (50.0%) | 8 (66.7%) | 0 | 4 (33.3%) | 8 (66.7%) | 100.0% |
| **Lung TSP2 (*n* = 19)** | | | | | | |
| Untuned 4B (threshold 0.75) | 6 (31.6%) | 10 (52.6%) | 2 | 7 (36.8%) | 12 (63.2%) | 83.3% |
| Untuned 4B (threshold 0.0) | 6 (31.6%) | 13 (68.4%) | 4 | 2 (10.5%) | 17 (89.5%) | 76.5% |
| AnnoTuneAgent local (fine-tuned) | 8 (42.1%) | 11 (57.9%) | 3 | 5 (26.3%) | 14 (73.7%) | 78.6% |
| marker_only (no LLM) | 8 (42.1%) | 11 (57.9%) | 2 | 6 (31.6%) | 13 (68.4%) | 84.6% |
| **Lung TSP14 (*n* = 13)** | | | | | | |
| Untuned 4B (threshold 0.75) | 2 (15.4%) | 5 (38.5%) | 1 | 7 (53.8%) | 6 (46.2%) | 83.3% |
| Untuned 4B (threshold 0.0) | 3 (23.1%) | 6 (46.2%) | 1 | 6 (46.2%) | 7 (53.8%) | 85.7% |
| AnnoTuneAgent local (fine-tuned) | 5 (38.5%) | 7 (53.8%) | 1 | 5 (38.5%) | 8 (61.5%) | 87.5% |
| marker_only (no LLM) | 7 (53.8%) | 9 (69.2%) | 1 | 3 (23.1%) | 10 (76.9%) | 90.0% |
| **Liver TSP19 (*n* = 13)** | | | | | | |
| Untuned 4B (threshold 0.75) | 5 (38.5%) | 8 (61.5%) | 2 | 3 (23.1%) | 10 (76.9%) | 80.0% |
| Untuned 4B (threshold 0.0) | 4 (30.8%) | 9 (69.2%) | 2 | 2 (15.4%) | 11 (84.6%) | 81.8% |
| AnnoTuneAgent local (fine-tuned) | 6 (46.2%) | 8 (61.5%) | 1 | 4 (30.8%) | 9 (69.2%) | 88.9% |
| marker_only (no LLM) | 4 (30.8%) | 6 (46.2%) | 3 | 4 (30.8%) | 9 (69.2%) | 66.7% |
| **Liver TSP14 (*n* = 13)** | | | | | | |
| Untuned 4B (threshold 0.75) | 4 (30.8%) | 6 (46.2%) | 2 | 5 (38.5%) | 8 (61.5%) | 75.0% |
| Untuned 4B (threshold 0.0) | 4 (30.8%) | 6 (46.2%) | 2 | 5 (38.5%) | 8 (61.5%) | 75.0% |
| AnnoTuneAgent local (fine-tuned) | 6 (46.2%) | 6 (46.2%) | 1 | 6 (46.2%) | 7 (53.8%) | 85.7% |
| marker_only (no LLM) | 9 (69.2%) | 9 (69.2%) | 2 | 2 (15.4%) | 11 (84.6%) | 81.8% |
| **Mouse post-flu lung (*n* = 14)** | | | | | | |
| Untuned 4B (threshold 0.75) | 8 (57.1%) | 8 (57.1%) | 2 | 4 (28.6%) | 10 (71.4%) | 80.0% |
| Untuned 4B (threshold 0.0) | 9 (64.3%) | 10 (71.4%) | 3 | 1 (7.1%) | 13 (92.9%) | 76.9% |
| AnnoTuneAgent local (fine-tuned) | 7 (50.0%) | 9 (64.3%) | 2 | 3 (21.4%) | 11 (78.6%) | 81.8% |
| marker_only (no LLM) | 6 (42.9%) | 9 (64.3%) | 3 | 2 (14.3%) | 12 (85.7%) | 75.0% |
| **Mouse chow liver (*n* = 11)** | | | | | | |
| Untuned 4B (threshold 0.75) | 4 (36.4%) | 6 (54.5%) | 0 | 5 (45.5%) | 6 (54.5%) | 100.0% |
| Untuned 4B (threshold 0.0) | 5 (45.5%) | 9 (81.8%) | 1 | 1 (9.1%) | 10 (90.9%) | 90.0% |
| AnnoTuneAgent local (fine-tuned) | 5 (45.5%) | 10 (90.9%) | 0 | 1 (9.1%) | 10 (90.9%) | 100.0% |
| marker_only (no LLM) | 3 (27.3%) | 6 (54.5%) | 2 | 3 (27.3%) | 8 (72.7%) | 75.0% |
| **Mouse muscle snRNA-seq (*n* = 13)** | | | | | | |
| Untuned 4B (threshold 0.75) | 2 (15.4%) | 2 (15.4%) | 0 | 11 (84.6%) | 2 (15.4%) | 100.0% |
| Untuned 4B (threshold 0.0) | 2 (15.4%) | 2 (15.4%) | 2 | 9 (69.2%) | 4 (30.8%) | 50.0% |
| AnnoTuneAgent local (fine-tuned) | 6 (46.2%) | 6 (46.2%) | 0 | 7 (53.8%) | 6 (46.2%) | 100.0% |
| marker_only (no LLM) | 7 (53.8%) | 9 (69.2%) | 2 | 2 (15.4%) | 11 (84.6%) | 81.8% |
| **LUAD TME KNUH22 (*n* = 16)** | | | | | | |
| Untuned 4B (threshold 0.75) | 4 (25.0%) | 8 (50.0%) | 2 | 6 (37.5%) | 10 (62.5%) | 80.0% |
| Untuned 4B (threshold 0.0) | 5 (31.2%) | 11 (68.8%) | 5 | 0 (0.0%) | 16 (100.0%) | 68.8% |
| AnnoTuneAgent local (fine-tuned) | 7 (43.8%) | 11 (68.8%) | 1 | 4 (25.0%) | 12 (75.0%) | 91.7% |
| marker_only (no LLM) | 6 (37.5%) | 11 (68.8%) | 1 | 4 (25.0%) | 12 (75.0%) | 91.7% |
| **OPSCC TME HN481 (*n* = 22)** | | | | | | |
| Untuned 4B (threshold 0.75) | 6 (27.3%) | 7 (31.8%) | 4 | 11 (50.0%) | 11 (50.0%) | 63.6% |
| Untuned 4B (threshold 0.0) | 7 (31.8%) | 9 (40.9%) | 4 | 9 (40.9%) | 13 (59.1%) | 69.2% |
| AnnoTuneAgent local (fine-tuned) | 8 (36.4%) | 9 (40.9%) | 0 | 13 (59.1%) | 9 (40.9%) | 100.0% |
| marker_only (no LLM) | 7 (31.8%) | 10 (45.5%) | 3 | 9 (40.9%) | 13 (59.1%) | 76.9% |
| **Breast TME D0 (*n* = 11)** | | | | | | |
| Untuned 4B (threshold 0.75) | 3 (27.3%) | 5 (45.5%) | 2 | 4 (36.4%) | 7 (63.6%) | 71.4% |
| Untuned 4B (threshold 0.0) | 3 (27.3%) | 5 (45.5%) | 2 | 4 (36.4%) | 7 (63.6%) | 71.4% |
| AnnoTuneAgent local (fine-tuned) | 4 (36.4%) | 4 (36.4%) | 0 | 7 (63.6%) | 4 (36.4%) | 100.0% |
| marker_only (no LLM) | 2 (18.2%) | 2 (18.2%) | 1 | 8 (72.7%) | 3 (27.3%) | 66.7% |
| **Crohn ileum p026 (*n* = 15)** | | | | | | |
| Untuned 4B (threshold 0.75) | 3 (20.0%) | 7 (46.7%) | 2 | 6 (40.0%) | 9 (60.0%) | 77.8% |
| Untuned 4B (threshold 0.0) | 4 (26.7%) | 9 (60.0%) | 3 | 3 (20.0%) | 12 (80.0%) | 75.0% |
| AnnoTuneAgent local (fine-tuned) | 4 (26.7%) | 9 (60.0%) | 1 | 5 (33.3%) | 10 (66.7%) | 90.0% |
| marker_only (no LLM) | 4 (26.7%) | 6 (40.0%) | 1 | 8 (53.3%) | 7 (46.7%) | 85.7% |
| **Psoriasis skin Psor3 (*n* = 17)** | | | | | | |
| Untuned 4B (threshold 0.75) | 3 (17.6%) | 4 (23.5%) | 4 | 9 (52.9%) | 8 (47.1%) | 50.0% |
| Untuned 4B (threshold 0.0) | 6 (35.3%) | 8 (47.1%) | 4 | 5 (29.4%) | 12 (70.6%) | 66.7% |
| AnnoTuneAgent local (fine-tuned) | 6 (35.3%) | 9 (52.9%) | 3 | 5 (29.4%) | 12 (70.6%) | 75.0% |
| marker_only (no LLM) | 5 (29.4%) | 11 (64.7%) | 5 | 1 (5.9%) | 16 (94.1%) | 68.8% |
| **Lung snRNA-seq D046 (*n* = 20)** | | | | | | |
| Untuned 4B (threshold 0.75) | 4 (20.0%) | 6 (30.0%) | 1 | 13 (65.0%) | 7 (35.0%) | 85.7% |
| Untuned 4B (threshold 0.0) | 7 (35.0%) | 12 (60.0%) | 3 | 5 (25.0%) | 15 (75.0%) | 80.0% |
| AnnoTuneAgent local (fine-tuned) | 10 (50.0%) | 15 (75.0%) | 1 | 4 (20.0%) | 16 (80.0%) | 93.8% |
| marker_only (no LLM) | 6 (30.0%) | 9 (45.0%) | 2 | 9 (45.0%) | 11 (55.0%) | 81.8% |
| **Kidney snRNA-seq control_3 (*n* = 13)** | | | | | | |
| Untuned 4B (threshold 0.75) | 2 (15.4%) | 2 (15.4%) | 0 | 11 (84.6%) | 2 (15.4%) | 100.0% |
| Untuned 4B (threshold 0.0) | 2 (15.4%) | 6 (46.2%) | 2 | 5 (38.5%) | 8 (61.5%) | 75.0% |
| AnnoTuneAgent local (fine-tuned) | 6 (46.2%) | 9 (69.2%) | 0 | 4 (30.8%) | 9 (69.2%) | 100.0% |
| marker_only (no LLM) | 4 (30.8%) | 9 (69.2%) | 1 | 3 (23.1%) | 10 (76.9%) | 90.0% |

Notes: Untuned Qwen3.5-4B is the unsloth/Qwen3.5-4B-GGUF Q6_K base model, run through the same high_neg prompts, GBNF constraints, and deterministic marker-based checks as the fine-tuned model. Named = judged clusters receiving a label (coverage); Precision = selective CL-DAG precision among named clusters, CL-Right / (CL-Right + Wrong). Paired exact McNemar tests [44] on the 235 judged clusters: untuned (0.75) vs fine-tuned, Exact *p* = 1.2 × 10⁻⁷, CL-Right *p* = 4.6 × 10⁻⁸, incorrect assignments 25 vs 16 (*p* = 0.064, adj. *p* = 0.127; dataset-bootstrap difference +3.8 points, 95% CI 0.0 to 7.7); untuned (0.0) vs fine-tuned (0.75), incorrect assignments 41 vs 16 (*p* = 1.3 × 10⁻⁵); untuned (0.75) vs marker_only, CL-Right *p* = 3.1 × 10⁻⁴, Exact *p* = 0.0016, incorrect assignments 25 vs 29 (*p* = 0.52). Re-running the original seven datasets reproduced 102/104 untuned labels at threshold 0.75 (margin *r* = 0.989). adj. *p*, Benjamini–Hochberg-adjusted exact McNemar *p* across the two 16-dataset wrong-call comparisons at threshold 0.75 [45]; *p*, unadjusted exact McNemar *p* (single or exploratory comparisons).

**Supplementary Table S5. The 14 mouse benchmark clusters with <50% mapped author cells (mouse lung, 7; mouse liver, 4; mouse skeletal muscle snRNA-seq, 3).**

| **Mouse dataset** | **Cluster(s)** | **Author / CELLxGENE label (CL ID)** | **Reason for <50% mapped author cells** |
| --- | --- | --- | --- |
| Mouse post-flu lung | 0 | AF1, alveolar type 1 fibroblast cell (CL:4028004) | Newer CL:4028xxx term absent from the cell_type → mouse dictionary mapping table |
| Mouse post-flu lung | 1, 2, 3, 18 | CAP1, alveolar capillary type 1 endothelial cell (CL:4028002) | Newer CL:4028xxx term absent from the cell_type → mouse dictionary mapping table |
| Mouse post-flu lung | 15 | CAP2, alveolar capillary type 2 endothelial cell (CL:4028003) | Newer CL:4028xxx term absent from the cell_type → mouse dictionary mapping table |
| Mouse post-flu lung | 12 | Secretory cell (CL:0000151; 88 cells) | Broad label; the mouse lung dictionary lists club and goblet cells but no broad secretory-cell entry |
| Mouse chow liver | 6, 7 | Dendritic cell (CL:0000451; 149 and 132 cells) | Broad label; the mouse liver dictionary splits dendritic cells into cDC1, cDC2, pDC, and migratory DC |
| Mouse chow liver | 2 | Author seurat_clusters: Basophil; CELLxGENE: neuron associated cell (CL:0000095) | Upstream CELLxGENE CL mislabel, absent from the liver dictionary |
| Mouse chow liver | 12 | Author seurat_clusters: Neutrophil; CELLxGENE: interneuron (CL:0000099) | Upstream CELLxGENE CL mislabel, absent from the liver dictionary |
| Mouse muscle snRNA-seq | 4 | MTJ, myotendinous junction nucleus (CL:4052024; 210 cells) | Specialized myonuclear subtype absent from the mouse muscle dictionary |
| Mouse muscle snRNA-seq | 15 | NMJ, neuromuscular junction nucleus (CL:4052025; 98 cells) | Specialized myonuclear subtype absent from the mouse muscle dictionary |
| Mouse muscle snRNA-seq | 13 | Adipocyte (CL:0000136; 181 cells) | Entry is listed on the adipose tissue page, not the muscle page |

Notes: These clusters were left unjudged because the benchmark preparation step that maps CELLxGENE cell_type labels and CL IDs to mouse dictionary names [32] did not match them; they are not low-quality or mixed clusters. Cluster IDs are Leiden cluster labels in the prepared benchmark files.
